# Two distinct regulators modulate Lon-mediated proteolysis through a common binding site within the Lon N-terminal domain

**DOI:** 10.64898/2026.12.11.773169

**Authors:** Deike J. Omnus, Max Louski, Rebecka Eriksson Thulstrup, Katie Xiao Sian Foo, Lucas Hultgren, Simon Ekström, Axel Leppert, Michael Landreh, Kristina Jonas

**Author notes:** Contributed equally (Max Louski, Rebecka Eriksson Thulstrup).

## Abstract

The conserved Lon protease is critical for maintaining protein homeostasis and regulating diverse cellular processes across bacteria, archaea and eukaryotic organelles. Despite its importance, how Lon activity and substrate selectivity are regulated remains poorly understood. Here, we identify LarQ, a YccV-domain protein and HspQ homolog, as a Lon regulator in *Caulobacter crescentus* that selectively alters substrate degradation. Although LarQ is structurally distinct from the known regulator LarA, both proteins bind the same conserved site in the Lon N-terminal domain, with their C-termini engaging a common binding pocket. Strikingly, despite sharing this mode of Lon engagement, LarA and LarQ affect the degradation of distinct yet overlapping Lon substrate groups. Furthermore, unlike LarA and enterobacterial HspQ, LarQ is not induced by proteotoxic stress, indicating that it controls Lon under different conditions. Our findings reveal how a single regulatory interface within Lon can accommodate structurally diverse regulators and generate distinct regulatory outputs.

## Introduction

All cells, but especially unicellular organisms like bacteria, are constantly challenged by environmental changes, for example, fluctuations in nutrient availability, temperature, or exposure to stressors like antibiotics or host immune responses. Growth transitions in response to such changing conditions are accompanied by extensive remodelling of the proteome, which is achieved through precisely controlled transcription, translation, and regulated proteolysis^1^.

In bacteria, proteolysis is executed by ATP-dependent proteases that selectively degrade specific proteins.^2^ Among the major ATP-dependent proteases is the homohexameric Lon protease that is conserved across the three domains of life^3^. Each Lon monomer consists of three domains: an N-terminal domain (NTD), an AAA+ (ATPases Associated with diverse cellular Activities) domain and a C-terminal peptidase domain. In addition to degrading native proteins for regulatory purposes^4–8^, Lon has an important role in degrading damaged or misfolded proteins under proteotoxic stress conditions to maintain protein homeostasis^9–11^. Lon recognizes degron sequences in its substrates that are accessible at protein termini or may be exposed after unfolding and are rich in aromatic and hydrophobic amino acid residues^10,12–15^. The Lon NTD has long been suggested to mediate substrate interaction. Specifically, the N-terminal globular subdomain that is connected to the AAA+ domain via a flexible long helical region was proposed to aid in the capture of substrates through hydrophobic patches that bind misfolded proteins^14^.

To ensure timely and specific substrate degradation, Lon activity must be tightly controlled. Generally, adjustments of protease activity and substrate selection can be achieved by interaction with regulatory proteins, also called protease adaptors^16^. However, despite extensive research on Lon, less than a handful of regulatory proteins that modulate substrate degradation have been described and their mode of action remain incompletely characterized.

In the firmicute *Bacillus subtilis*, the protein SmiA functions as a Lon adaptor for the flagellar regulator SwrA, facilitating SwrA degradation by tethering it to Lon and priming SwrA to present a degron sequence^7,17^. In Proteobacteria, recent studies have identified two allosteric activators of Lon, LarA and HspQ^12,13^. Although phylogenetically distinct, these proteins share several functional features. Both are heat shock proteins that are upregulated in response to proteotoxic stress and strongly enhance the degradation of subsets of Lon substrates via interaction with Lon through C-terminal degron sequences^12,13^. LarA and HspQ are themselves Lon substrates, which is thought to provide a mechanism for temporally restricting their effects on Lon^12,13^. LarA function has been characterized in *Caulobacter crescentus*^12^, and its distribution is restricted to a group of alphaproteobacteria, while HspQ was shown to act as a direct Lon regulator in the enterobacteria *Yersinia pestis* and *Salmonella enterica* but has a broader phylogenetic distribution^13,18^.

HspQ was previously designated YccV, and this nomenclature is still used to annotate homologous domains within proteins as YccV domain. The YccV domain resembles an SH3 (Src Homology 3) domain and consists predominantly of β-strands followed by a C-terminal α-helix^19^. This conserved domain is present in HspQ homologs across a wide range of bacterial species and also occurs in eukaryotic proteins. For example, the ClpF adaptor for the Clp protease in plant chloroplasts^20^, the POLDIP2 (polymerase δ-interacting protein 2), an adaptor for the CLPXP protease in mitochondria^21^, and FBXO21 (F-box only protein 21), which functions as an adaptor for ubiquitination-mediated proteasomal degradation in mammals^22,23^, all contain a YccV domain. The confined occurrence of the YccV domain in proteins associated with diverse protein degradation systems suggests that it functions as a protein-protein interaction module specifically in proteolytic pathways.

Here, we describe LarQ, an YccV/HspQ homolog of *C. crescentus,* as the second Lon regulator identified in this organism in addition to LarA and elucidate how these two regulators modulate Lon-mediated degradation. Unlike LarA and enterobacterial HspQ, LarQ is not a heat shock protein, suggesting that it regulates Lon under distinct physiological conditions. We find that LarQ activates Lon-dependent degradation of specific substrates while also regulating a subset of Lon substrates shared with LarA. Intriguingly, LarQ binds the same structurally conserved site in the globular Lon N-terminal domain as LarA. This site contains a central pocket with residues essential for Lon regulation, which both LarQ and LarA engage through their C-terminal histidine residues. Together, our data establish the Lon NTD domain as a regulatory hub that integrates regulatory inputs to generate selective proteolytic outputs.

## Results

### *C. crescentus* encodes a YccV / HspQ homolog that is not a heat shock protein

*C. crescentus* possesses an uncharacterized protein encoded by CCNA_01685, which shares sequence similarity with characterized bacterial HspQ and other evolutionary widespread YccV domain proteins (**Fig. 1a**, **Fig. S1**). Moreover, comparisons of the AlphaFold3 predicted structures of CCNA_01685 with the ones of *Y. pestis* HspQ and the YccV domain of ClpF revealed a characteristic YccV-like fold (**Fig. 1b**). Based on the experiments presented in this study, we named CCNA_01685 LarQ (Lon activity regulator Q).

**Figure 1.**
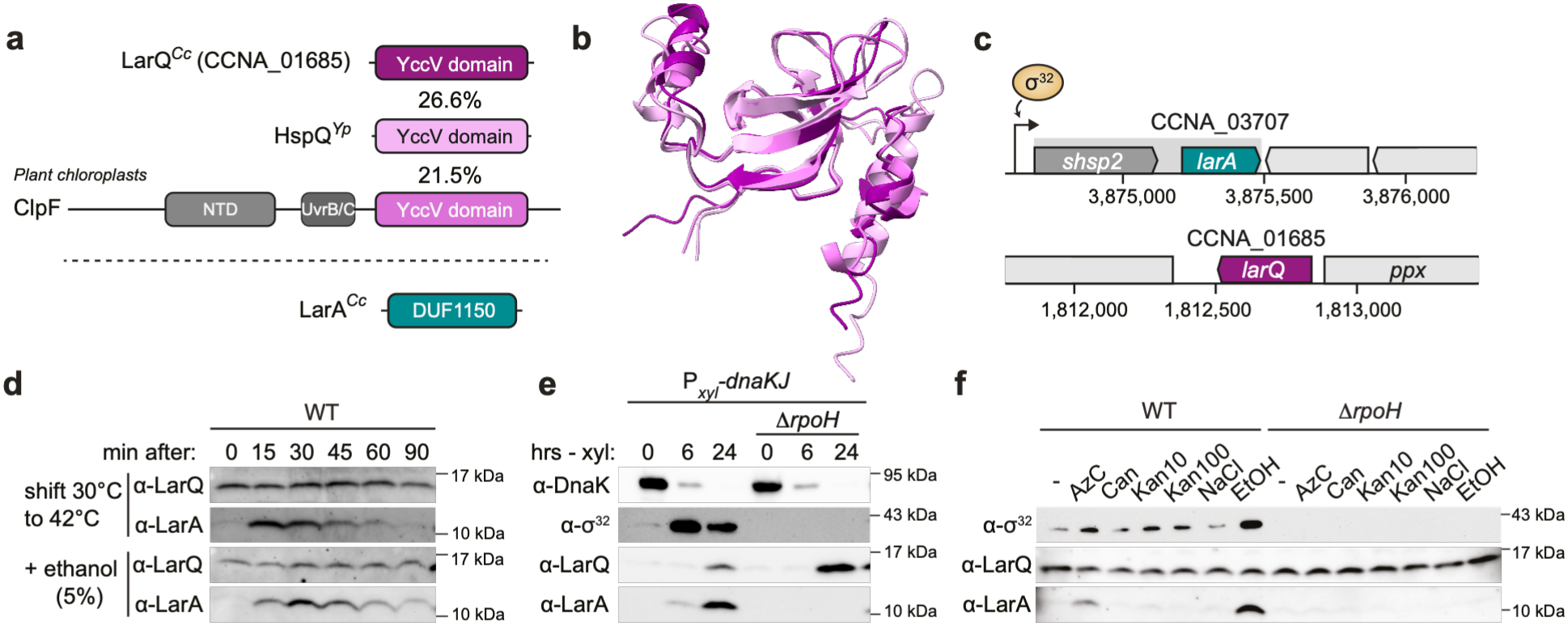
*C. crescentus* LarQ has a YccV domain and is an HspQ homolog but not a heat shock protein. **a)** Schematic illustrations of *C. crescentus* LarQ (CCNA_01685, 109 amino acids); *Y. pestis* HspQ, 105 amino acids; *Arabidopsis thaliana* ClpF, 330 amino acids (NTD: N-terminal domain 66-138, UvrB/C domain 153-188, YccV-like domain 203-310). Pairwise sequence alignment (Emboss needle provided by EMBL-EBI) revealed 26.6% sequence identity between *Cc* LarQ and *Yp* HspQ as well as 21.5% sequence identity between *Yp* HspQ and residues 203-310 of *At* ClpF. **b)** Superposition of structural models of YccV-like domains (*Cc* LarQ (1-109), *Yp* HspQ (1-105), *At* ClpF (201-310), predicted by AlphaFold3 and visualized with ChimeraX. **c)** Schematic representation of the genomic regions encoding LarA (CCNA_03707) and LarQ (CCNA_01685), respectively. *larA* is co-operonic with *shsp2* and induced by σ^32^ while the region upstream of *larQ* lacks a heat shock promoter. **d)** Immunoblots showing LarQ and LarA levels in WT cells. Samples were taken before (0) and at the indicated time points after shifting the cultures from 30 °C to 42 °C or after addition of ethanol (final conc. 5%). Representative data are shown. **e)** Immunoblots showing DnaK, σ^32^ (encoded by *rpoH*), LarQ and LarA levels in the *P_xyl_-dnaKJ* depletion strain and the *P_xyl_-dnaKJ* Δ*rpoH* strain. Samples were taken at the indicated time points after change of growth medium from non-depleting with xylose to DnaKJ depleting medium without xylose (−xyl). Representative data are shown; *n* = 3 biologically independent samples **f)** Immunoblots showing σ^32^, LarQ and LarA levels in WT an Δ*rpoH* strains. Samples were taken before (-) and 30 min after addition of various compounds inducing proteotoxic stress; azetidine-2-carboxylate (AzC; 10 mM final), L-canavanine (Can; 1.25 mg/ml final), kanamycin (Kan10; 2.5 μg/ml final and Kan100; 25 μg/ml final), sodium chloride (NaCl; 500 mM final) and ethanol (EtOH; 5% final). Representative data are shown.

Enterobacterial HspQ and the *C. crescentus* Lon regulator LarA, which contains a conserved domain annotated as DUF1150 (**Fig. 1a**), strongly accumulate in response to proteotoxic stress, and the corresponding genes are members of the σ³²-dependent heat-shock regulon. In the case of *larA*, the gene is organized in an operon with a gene encoding a small heat shock protein (**Fig. 1c**). In contrast, CCNA_01685 / *larQ* is a stand-alone gene (**Fig. 1c**), and previous transcriptomic data suggest that it is not part of the σ³² regulon^24^. To directly test whether LarQ levels are regulated in response to proteotoxic stress, we generated a LarQ-specific antibody (**Fig. S2**) and monitored LarQ protein levels by Western blot analysis in unstressed cells and in cells exposed to 42°C heat shock or 5% ethanol. Consistent with previous findings, both treatments caused strong upregulation of LarA (**Fig. 1d**). In contrast, LarQ levels were not notably affected by either stress condition (**Fig. 1d**). Moreover, whereas LarA was barely detectable in the absence of stress, LarQ was readily detectable under non-stress condtions.

The σ³²-dependent heat shock response is regulated by the DnaK-DnaJ (DnaKJ) chaperone system, which sequesters σ³² under optimal conditions, thereby limiting its transcriptional activity^24,25^. Depletion of DnaKJ releases σ³² and thereby triggers strong transcriptional induction of heat shock genes, including *larA* resulting in increased protein levels (**Fig. 1e**)^12,24^. Interestingly, we also observed a modest increase in LarQ levels after 24 hours of DnaKJ depletion (**Fig. 1e**). However, unlike for LarA, this increase was not abolished in an Δ*rpoH* mutant, but was instead further enhanced in this mutant. These results indicate that *larQ* is not σ³²-regulated and suggest that its expression is upregulated by a distinct mechanism in response to prolonged DnaKJ depletion, a condition which leads in *C. crescentus* to growth and cell cycle arrest^5^. We also examined the effects of several additional stressors known to promote protein misfolding, and found that unlike LarA, LarQ levels remained largely unchanged across treatments and genetic backgrounds (**Fig. 1f**). Collectively, these data demonstrate that *larQ* expression in *C. crescentus* is not induced by proteotoxic stress and is not part of the σ³² (RpoH)-dependent heat shock regulon, suggesting that LarQ functions under other conditions than LarA and enterobacterial HspQ.

### LarQ is a regulator and substrate of Lon

We next investigated if LarQ can function as a Lon regulator like its HspQ homologs and LarA. To this end, we monitored the degradation of known Lon substrates by Lon in an *in vitro* degradation assay with purified proteins in the absence or presence of LarQ. The presence of LarQ clearly enhanced the degradation of FliX, SciP and SigT (**Fig. 2a-b**, **Fig. S3a**), three Lon substrates previously shown to be affected by LarA^12,26^. Interestingly, LarQ also enhanced Lon-mediated degradation of DnaA (**Fig. 2c**), a Lon substrate whose degradation is not enhanced by presence of LarA^27^.

**Figure 2.**
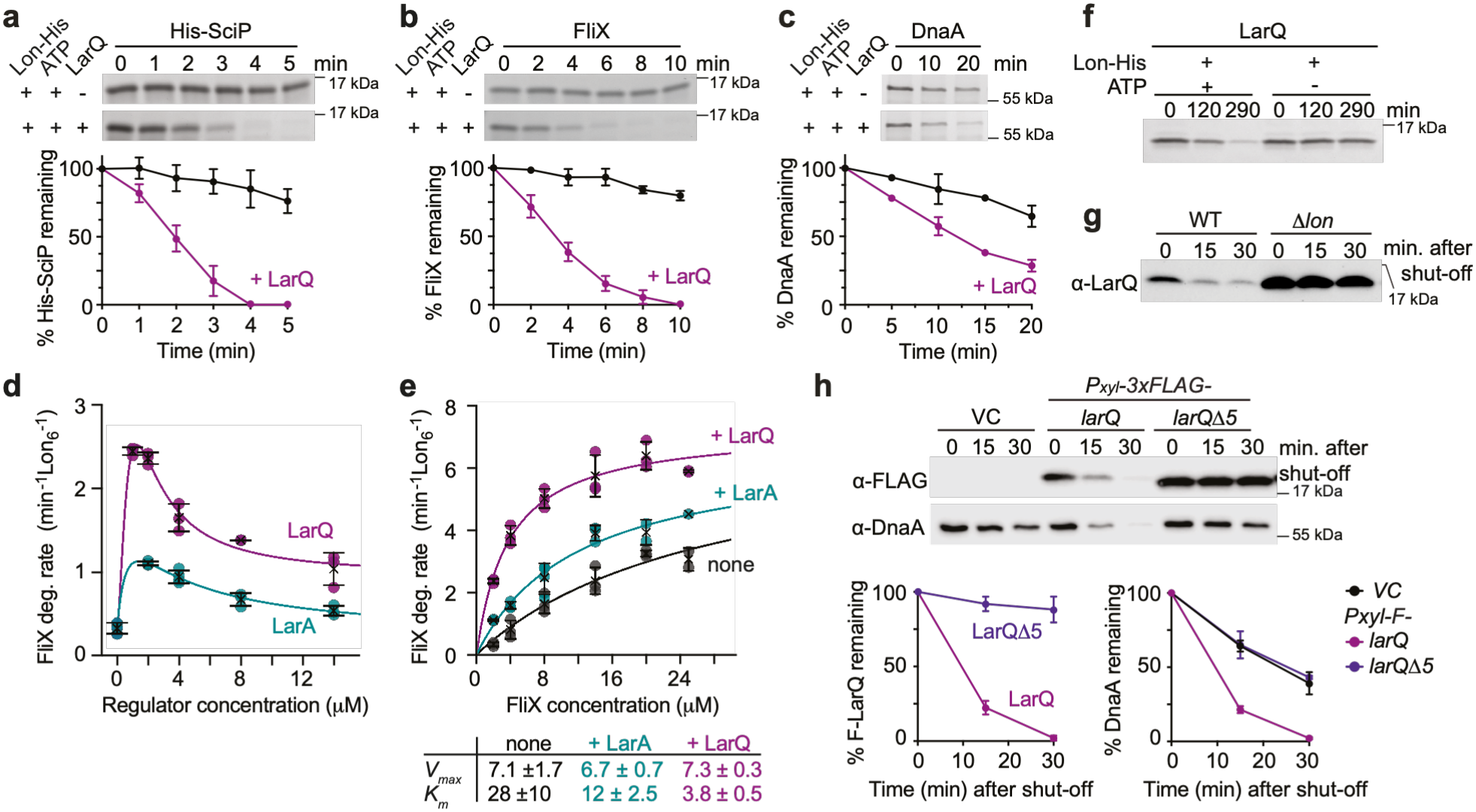
LarQ is a Lon regulator and substrate. **a)** *In vitro* degradation of His-SciP by Lon-His in the absence (-) or presence of LarQ (+LarQ). Reactions contained 4 µM His-SciP, 4 µM LarQ when indicated, 0.125 µM Lon-His hexamer and an ATP regeneration system (+ATP; ATP, creatine phosphate, creatine kinase [CK]). Quantifications showing His-SciP protein levels (normalized to Lon-His levels) as mean values ± SD; *n* = 3 independent experiments. **b)** same as a) but *in vitro* degradation FliX (2 µM) without and + LarQ (3 µM). Quantifications showing FliX protein levels (normalized to Lon-His levels) as mean values ± SD; *n* = 3 independent experiments. **c)** same as a) but *in vitro* degradation of DnaA (1.5 µM) without and + LarQ (3 µM). Quantifications showing DnaA protein levels (normalized to Lon-His levels), mean values ± SD; *n* = 3 independent experiments except n=1 (5, 15 min timepoints). **d)** Degradation rates of FliX (2 µM) at increasing concentrations of LarQ or LarA (see methods section *analysis of in vitro degradation rates*). All reactions contained 0.125 µM Lon-His hexamer. Values represent means ± SD; *n* = 3 except n= 4 (2 and 4 µM LarA) independent experiments. **e)** FliX degradation rates at increasing FliX concentrations in the absence of regulator (none) or in the presence of 2 µM LarQ (+LarQ) or 2 µM LarA (+LarA). 0.125 µM Lon-His hexamer was used. Curves were fitted to a standard Michaelis-Menten equations (see Methods). Values represent means ± SD; *n* = 3 except n = 1 (25 µM FliX +LarA), n = 2 (25 µM FliX no regulator, 25 µM FliX +LarQ, 20 µM FliX +LarA), n = 4 (2 and 8 µM FliX +LarA) independent experiments. **f)** *In vitro* degradation of LarQ by Lon-His. Reactions contained 3 µM LarQ, 0.125 µM Lon-His hexamer with (+ATP) or without ATP regeneration system (ATP, creatine phosphate, creatine kinase [CK]). Representative data are shown; *n* = 3 independent experiments. **g)** *In vivo* stability of LarQ in wild type (WT) and Δ*lon* cells. Representative data are shown; *n* = 3 biologically independent samples from 2 independent experiments. **h)** Immunoblots showing *in vivo* stability of 3xFLAG-LarQ variants (α-FLAG) and DnaA (α-DnaA) in wild type cells harboring an empty vector (VC) or plasmids carrying *P_xyl_*-*3xFLAG-larQ* or *P_xyl_*-*3xFLAG-larQ*Δ*5*. Graphs show mean values ± SD of F-LarQ variant levels (left; *n* = 3, biologically independent samples) and of DnaA levels (right; *n* = 3, biologically independent samples).

By titrating LarQ concentrations, we found that its stimulatory effect on FliX degradation reached a maximum at 1-2 μM LarQ and gradually decreased at higher concentrations (**Fig. 2d**). The decrease in degradation rates at higher LarQ concentrations could indicate competition between LarQ and FliX for binding to Lon, an effect that was also visible but less pronounced for LarA (**Fig. 2d**). To assess how LarQ affects Lon degradation efficiency and substrate binding, we measured FliX degradation rates over a range of FliX concentrations in the absence of a regulator or in the presence of either LarQ or LarA and used Michaelis-Menten kinetics to calculate the *V_max_* and *K_m_*. Both regulators strongly decreased the apparent *K_m_* without substantially affecting *V_max_* (**Fig. 2e**), indicating that LarA and LarQ enhance Lon-mediated FliX degradation primarily by increasing the affinity of Lon for FliX. Of note, previous analyses of the effect of LarA on Lon-mediated degradation kinetics of the substrate SciP showed that LarA significantly affected both *K_m_* and *V_max_*^27^. Together with our new results on FliX degradation kinetics, this suggests that LarQ and LarA may enhance Lon activity both by increasing substrate binding affinity and by enhancing the proteolytic capacity of Lon and that their precise effects on Lon may vary depending on the affected substrate.

LarA and enterobacterial HspQ are themselves substrates of Lon^13,27^. In our *in vitro* degradation assays, we observed only negligible degradation of LarQ in the presence of other substrates within the time frame of 10 minutes (**Fig. S3b**), however, over prolonged incubation we observed its significant, albeit comparably slow ATP-dependent degradation (**Fig. 2f**). Lon-dependent degradation of LarQ was more pronounced *in vivo*, as assessed by Western blotting following a chloramphenicol-induced protein synthesis shut-off, which revealed rapid turnover of LarQ in the wild type and strong stabilization of LarQ in a *lon* mutant (**Fig. 2g**). We observed similarly fast turnover of N-terminally FLAG-tagged LarQ (F-LarQ) expressed from a plasmid with a xylose-inducible promoter (P*_xyl_*) (**Fig. 2h**). Interestingly, this degradation strongly depended on an intact C-terminus, as a truncated FLAG-LarQ variant lacking its five C-terminal amino acids (F-LarQΔ5) was strongly stabilized (**Fig. 2h**). Importantly, the C-terminal truncation not only affected LarQ degradation but also its regulatory effect on DnaA degradation. Whereas expression of F-LarQ significantly enhanced DnaA degradation *in vivo*, consistent with our *in vitro* data, expression of F-LarAΔ5 had no effect on DnaA stability (**Fig. 2h**). Together these results show that LarQ is a regulator and substrate of Lon, with its C-terminus being critical for both functions.

### LarQ and LarA affect the degradation of distinct and shared groups of Lon substrates

Having identified LarQ as a second Lon regulator in *C. crescentus* and observed that it regulates both LarA-affected Lon substrates (SciP, SigT and FliX) but also additional substrates (DnaA) (**Fig. 2a-c**), we sought to more broadly characterize the sets of Lon substrates affected by each regulator. With this aim, we analyzed regulator-induced proteome-wide changes using quantitative mass spectrometry coupled with TMT (Tandem Mass Tag) isobaric labelling. We compared strains expressing F-LarQ or F-LarA with strains expressing the corresponding C-terminally truncated variants (F-LarQΔ5 and F-LarAΔ5), as well as with a vector control strain (VC). In contrast to expression of the full-length regulators, expression of F-LarQΔ5 or F-LarAΔ5 did not result in significant changes of the proteome relative to the VC strain (**Fig. S4a-b**). Together with our previous findings that the C-termini of LarA and LarQ are critical for their function as Lon regulators (**Fig. 2h**)^12^, these data indicate that the proteome changes induced by the full-length regulators are mediated via their interaction with Lon. We therefore normalized the proteome profiles of F-LarQ and F-LarA to those of their corresponding Δ5 variants to assess the Lon-dependent effects of each regulator.

This analysis revealed that overexpression of LarQ and LarA altered the abundance of partially overlapping but largely distinct sets of proteins, including groups that were either up- or downregulated by each regulator (**Fig. 3a-b**). Among the proteins affected by LarQ or LarA were several previously proposed^4^ and validated Lon substrates^4,5,12,26,28,29^, consistent with the observed changes in protein levels being mediated through Lon-dependent degradation. Comparison of the proteins affected by LarQ and LarA, respectively, revealed an overlap of 53 proteins that were downregulated by both regulators (**Fig. 3c**). In addition, 26 of the proteins that were upregulated by LarQ were also upregulated by LarA. Among the proteins downregulated by both LarA and LarQ was FliX (**Fig. 3a-b**), consistent with our *in vitro* data showing that both regulators strongly enhance FliX degradation (**Fig. 2b**). CheD, a chemotaxis protein previously categorized as a putative Lon substrate^4^, was also significantly downregulated by both *F-larA* and *F-larQ* expression (**Fig. 3a-b**). Consistent with this data, both regulators strongly enhanced the degradation of purified CheD *in vitro* (**Fig. 3d**, **Fig. S5c**). We also selected the putative Lon substrate CCNA_02516, a glutathione S-transferase, as a protein affected by F-LarQ in the proteomics experiment (**Fig. 3a**). *In vitro*, degradation of CCNA_02516 was enhanced to a similar extent by both regulators (**Fig. 3e**, **Fig. S5d**), although these effects were more modest than the LarA- and LarQ-dependent stimulation of CheD or FliX degradation.

**Figure 3.**
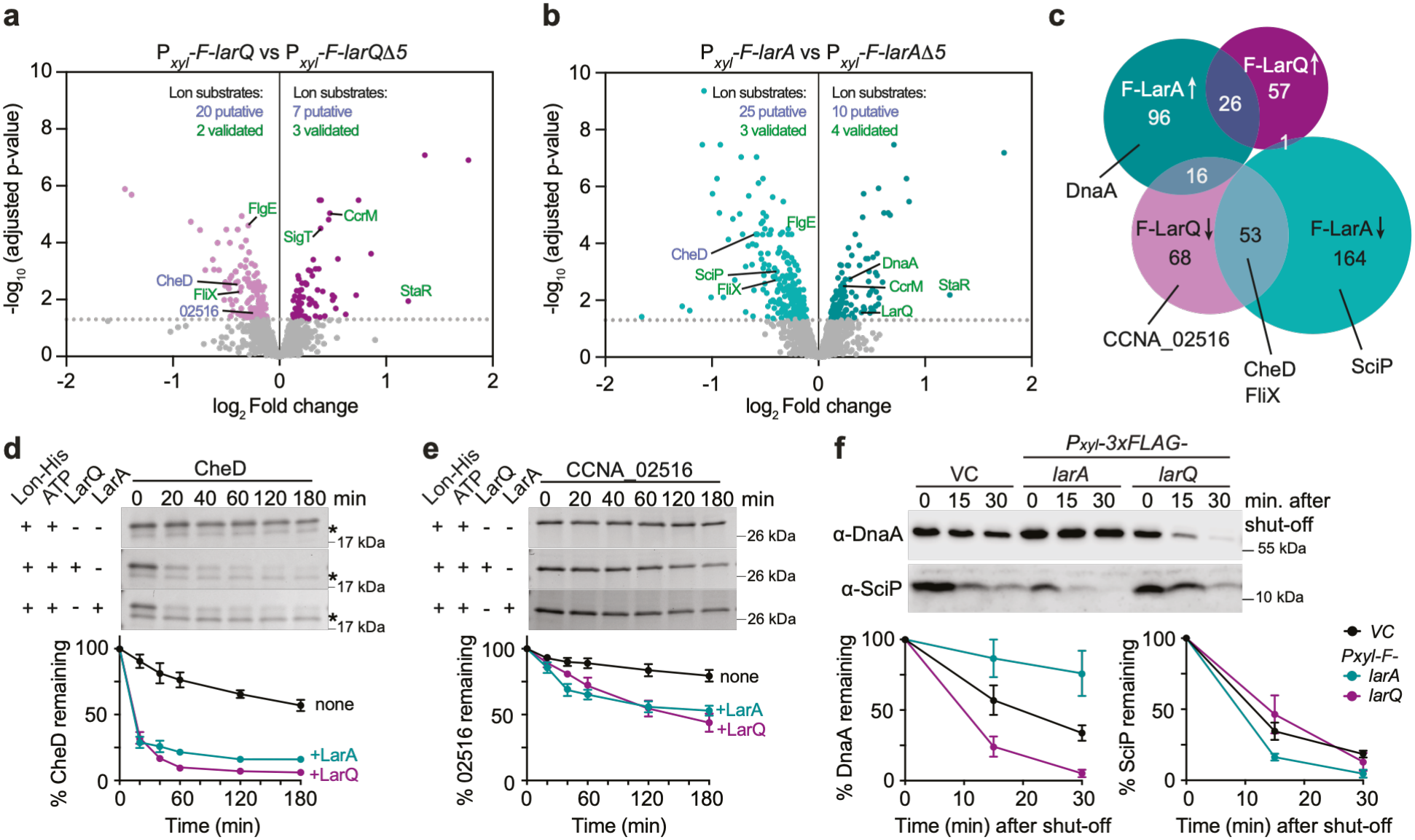
LarQ and LarA affect distinct yet overlapping Lon substrate pools. **a)** Volcano plot showing proteins affected by F-LarQ overexpression (*Pxyl-3xFLAG-larQ*) compared to F-LarQΔ5 overexpression (*Pxyl-3xFLAG-larQ*Δ*5*) for 2 hours. The validated Lon substrates StaR, CcrM, SigT, FliX and FlgE (labeled in green) as well as selected previously reported putative substrates^4^ (labeled in blue) are indicated. Analysis of three biological replicates (*n* = 3) is shown (see also **Supplementary Dataset S1**). **b)** same as in a) but overexpression of F-LarA (*Pxyl-3xFLAG-larA*) and F-LarAΔ5 (*Pxyl-3xFLAG-larA*Δ*5*). The validated Lon substrates DnaA, StaR, CcrM, LarQ, FliX, SciP and FlgE (labeled in green) as well as CheD and CCNA_02516 (labeled in blue) are indicated. The numbers of either validated or putative Lon substrates^4^ in the groups of up- and downregulated proteins is indicated in the top of the graphs. **c)** Venn diagram visualizing the protein pools affected by overexpression of F-LarQ and F-LarA, respectively (upward pointing arrow: level increased; downward pointing arrow: level decreased). Numbers indicate the size of the specific as well as the overlapping protein pools (see also **Supplementary Dataset S1**). **d)** *In vitro* degradation of CheD by Lon-His, either in the absence of regulator or with LarQ or LarA, respectively. The reactions contained 3 µM CheD, 0.125 µM Lon-His hexamer and an ATP regeneration system (ATP, creatine phosphate, creatine kinase [CK]) as well as 3 µM LarQ or 4 µM LarA where indicated. Quantifications showing CheD protein levels (normalized to CK levels) as mean values ± SD; *n* = 3 (+LarA and +LarQ), *n* = 6 (no regulator) independent experiments. **e)** same as d) but *in vitro* degradation of CCNA_02516 (3 µM) by Lon-His. **f)** Immunoblots showing *in vivo* stability of DnaA and SciP in wild type cells harboring an empty vector (VC) or plasmids carrying *P_xyl_*-*3xFLAG-larA* or *P_xyl_*-*3xFLAG-larQ*, respectively. The graphs show the mean values ± SD of DnaA levels (left; *n* = 6 (VC), *n* = 5 (*F-larA*), *n* = 4 (*F-larQ*) biologically independent samples) and of SciP levels (right; *n* = 6 (VC), *n* = 5 (*F-larA*), *n* = 4 (*F-larQ*) biologically independent samples.

Interestingly, our proteomics data revealed that LarQ and LarA had opposing effects on a group of 17 proteins (**Fig. 3c**). Of these, 16 were downregulated upon F-LarQ expression but upregulated upon F-LarA expression, whereas one protein showed the inverse pattern. *In vivo* stability assays indicated that DnaA is a Lon substrate inversely affected by the two regulators (**Fig. 3f**). Whereas F-LarQ expression enhanced DnaA degradation, F-LarA expression significantly stabilized DnaA^4^. The LarA-induced stabilization of DnaA could result from competition for Lon binding sites with other substrates whose degradation is enhanced by LarA. Similarly, competitive interactions may explain the LarA- and LarQ-induced upregulation of other Lon substrates, including StaR, CcrM, and SigT (**Fig. 3a-b**).

SciP was another substrate that was differentially regulated by F-LarA and F-LarQ *in vivo* (**Fig. 3a-b, f**), despite being similarly affected by both regulators *in vitro* (**Fig. 2a**). Whereas F-LarA expression enhanced SciP degradation *in vivo*, consistent with previous findings^12^, F-LarQ expression had no detectable effect (**Fig. 3f**). The apparent discrepancy between the *in vivo* and *in vitro* data may again indicate that competitive interactions between substrates broadly influence Lon substrate selectivity.

Together, our proteomic analysis revealed that LarA and LarQ affect distinct but partially overlapping sets of proteins, with both positive and negative effects. Together with our *in vitro* data, these findings support a model in which LarA and LarQ activate Lon-dependent degradation of specific subsets of substrates and that additional competitive interactions of substrates for binding sites cause the regulators to broadly reprogramme Lon substrate selectivity when overexpressed.

### LarQ and LarA bind to the same conserved site within the globular Lon NTD

Having established the regulatory effects caused by LarQ and LarA, we next sought to investigate how they interact with Lon. A recent study reported a co-structure of LarA in complex with the NTD of Lon, revealing a defined binding site within the N-terminal region of the NTD^30^. Similarly, an AlphaFold3 model prediction of LarA in complex with monomeric full-length Lon suggests an interaction interface at this site (**Fig. 4a**). Specifically, both the experimental structure and the AlphaFold3 predicted model indicate that LarA binds to a site with a central pocket in the NTD, which engages the C-terminus of LarA with multiple bonds from its C-terminal histidine residue^30^ (**Fig. 4b-c**). Strikingly, Alphafold3 predicts an interaction mode between LarQ and Lon that closely resembles that described for LarA and Lon (**Fig. 4a-c**). Despite their distinct overall structures, LarQ engages the same binding pocket through its C-terminus that also contains a C-terminal histidine, suggesting that LarQ and LarA may regulate Lon through a highly similar mechanism despite their different structures and distinct regulatory effects.

**Figure 4.**
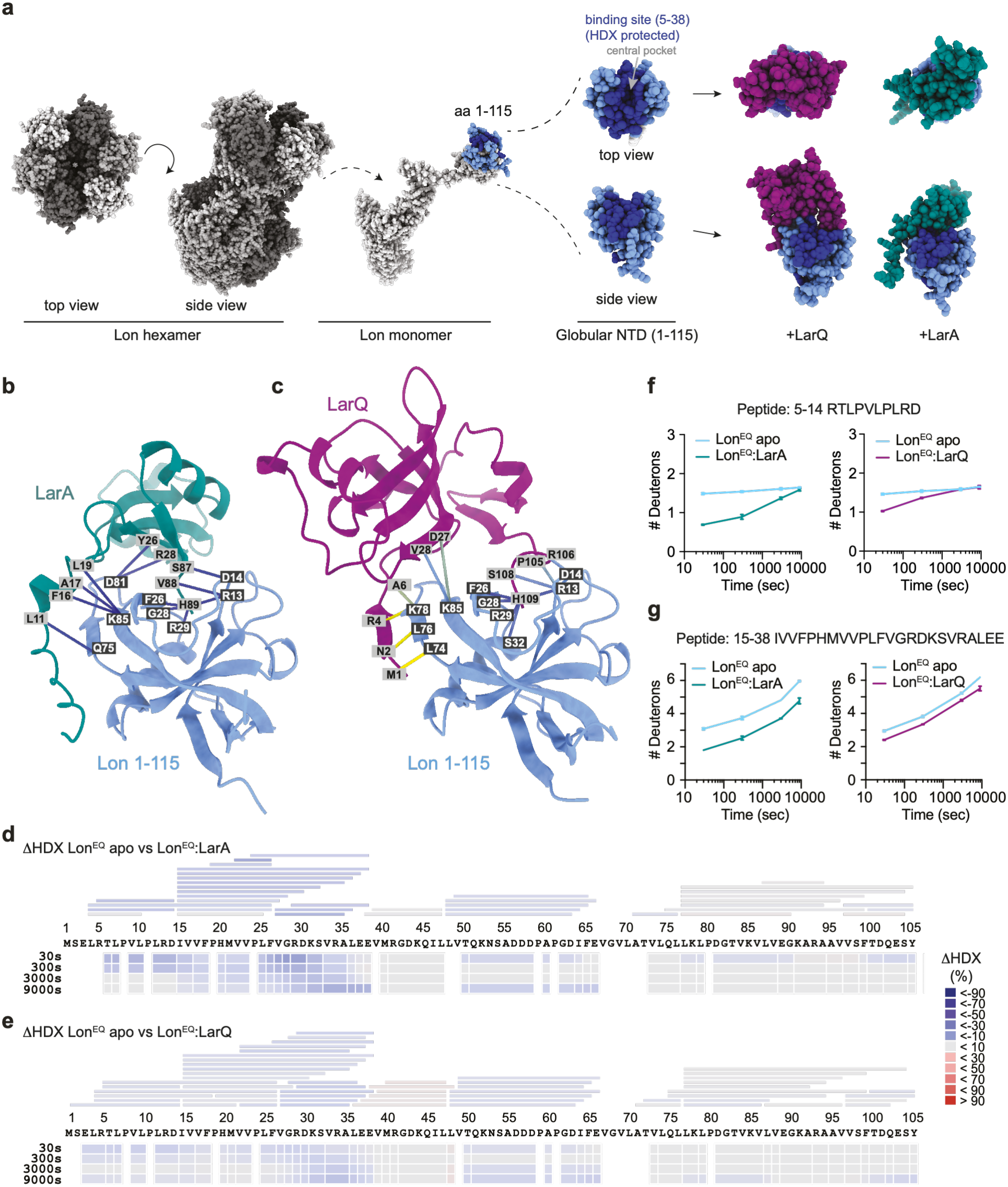
HDX-MS analysis reveals a common binding site for LarA and LarQ within the Lon NTD. **a)** AlphaFold3 generated structural model of a *C. crescentus* Lon hexamer (Sept. 01, 2025; model 0, ipTM=0.58, pTM=0.59; top and side view) as well as just one of the monomers visualized with ChimeraX. Amino acid residues 1-115 forming the globular NTD of Lon are colored light blue and residues 5-38 which were most protected from HDX in the presence of LarA and LarQ (see d and e) are colored dark blue. AlphaFold3 generated structural models of residues 1-115 of *C. crescentus* Lon in complex with LarQ (magenta; see c) as well as with LarA (teal; see b) visualized with ChimeraX (top and side view). **b)** AlphaFold3 predicted interaction model (June 01, 2026; model 0, ipTM=0.88, pTM=0.86) of Lon (residues 1-115, blue) and LarA (teal) visualized with ChimeraX (pseudobonds between interacting residues are shown using the AlphaFold contacts command with default settings: distance ≤ 3 Å, coloring according to PAE value). The predicted interacting residues of LarA and Lon are indicated in light grey and dark grey boxes, respectively. **c)** same as b) but predicted interaction model (June 01, 2026; model 0, ipTM=0.67, pTM=0.73) of Lon (residues 1-115, blue) and LarQ (magenta), the predicted interacting residues of LarQ and Lon are indicated in light grey and dark grey boxes, respectively. **d)** Differential HDX (ΔHDX) of Lon^EQ^ alone vs Lon^EQ^ + LarA (molar ratio 1:1) plotted as heat map visualizing differences in deuterium uptake of Lon-derived peptides (residues 1-105) between the samples at the different time points. Analyzed peptides are shown as bars above the heatmap, color-coded to the average deuterium uptake over all time points for each peptide. **e)** same as b) but differential HDX (ΔHDX) of Lon^EQ^ alone vs Lon^EQ^ + LarQ (molar ratio 1:1). **f)** and **g)** Deuterium uptake plots for representative Lon derived peptides from HDX-MS analyses. Graphs show the mean values ± SD *n* = 3).

To experimentally test the proposed interactions, we first employed native mass spectrometry and found that, similar to LarA, LarQ forms a stable complex with Lon at a stoichiometry of six LarQ molecules per Lon hexamer (**Fig. S6**). Next, we used unbiased hydrogen-deuterium exchange coupled to mass spectrometry (HDX-MS) analysis to map the interaction interface between full-length Lon and LarQ or LarA, respectively. To prevent degradation of LarQ and LarA degradation during these experiments, we used a Walker B motif mutant of Lon (Lon^EQ^) deficient in its unfoldase activity^12^. We compared the rate of exchange of backbone amide hydrogens with deuterons from heavy water in reactions containing either Lon^EQ^ alone (apo state) or Lon^EQ^ in mixtures with either LarA or LarQ, using a 1:1 molar ratio of Lon monomer to the respective regulator. The bulk of Lon^EQ^ (residues 106-799) showed no changes in HDX upon incubation with either LarQ or LarA (**Fig. S7**). In contrast, several regions within the N-terminal 105 residues of Lon^EQ^, most prominently residues 5-38, exhibited pronounced protection from HDX in the presence of each regulator (**Fig. 4d-e**). Strikingly, LarQ and LarA protected the same regions of Lon from HDX with highly similar kinetics. Peptides derived from the region around residues 5-14, such as RTLPVLPLRD, showed strong initial protection that progressively diminished over time (**Fig. 4f**). In contrast, peptides derived from the more internal regions around residues 15-38, such as IVVFPHMVVPLFVGRDKSVRALEE, exhibited the strongest and most sustained protection from deuteration (**Fig. 4g**). Together, the amino acid residues of these two regions compose the binding pocket for the C-terminal histidine residues of LarA and LarQ indicated in the AlphaFold3 model predictions. Thus, LarQ and LarA engage highly similar regions of the Lon NTD that match the interaction interfaces in models predicted by AlphaFold3.

### Mutations in the N-terminal binding site render Lon non-responsive to both regulators

To functionally validate the importance of the LarA and LarQ interactions with the N-terminal binding site of the Lon NTD, we designed mutations in the NTD predicted to disrupt these interactions. First, we generated and purified a Lon variant (Lon^FVGR^) in which four residues lining one rim of the binding-pocket central to the binding site, F26 V27 G28 and R29 (**Fig. 4b-c**, **Fig. 5a**), were substituted with alanine. Lon^FVGR^ degraded LarA and LarQ with kinetics similar to those of wild-type Lon *in vitro* (**Fig. 5b**), demonstrating that the mutant remains properly folded and proteolytically active. However, in stark contrast to wild-type Lon, degradation of FliX by Lon^FVGR^ was no longer stimulated by either LarA or LarQ. Instead, FliX was degraded with similar kinetics regardless of whether either regulator was present (**Fig. 5c-d**). Similar results were obtained for degradation of SigT (**Fig. S8a**), another Lon substrate whose degradation is stimulated by both LarQ and LarA *in vitro* (**Fig. S3a**)^26^. Moreover, degradation of His-SciP by Lon^FVGR^ was even slowed down in the presence of LarA and LarQ compared to in their absence (**Fig. S8b**). Together, these results demonstrate that mutations within the histidine residue binding pocket of Lon abolish the stimulatory effects of LarQ and LarA on Lon substrate degradation, supporting a critical role for this pocket in regulator-dependent control of Lon.

**Figure 5.**
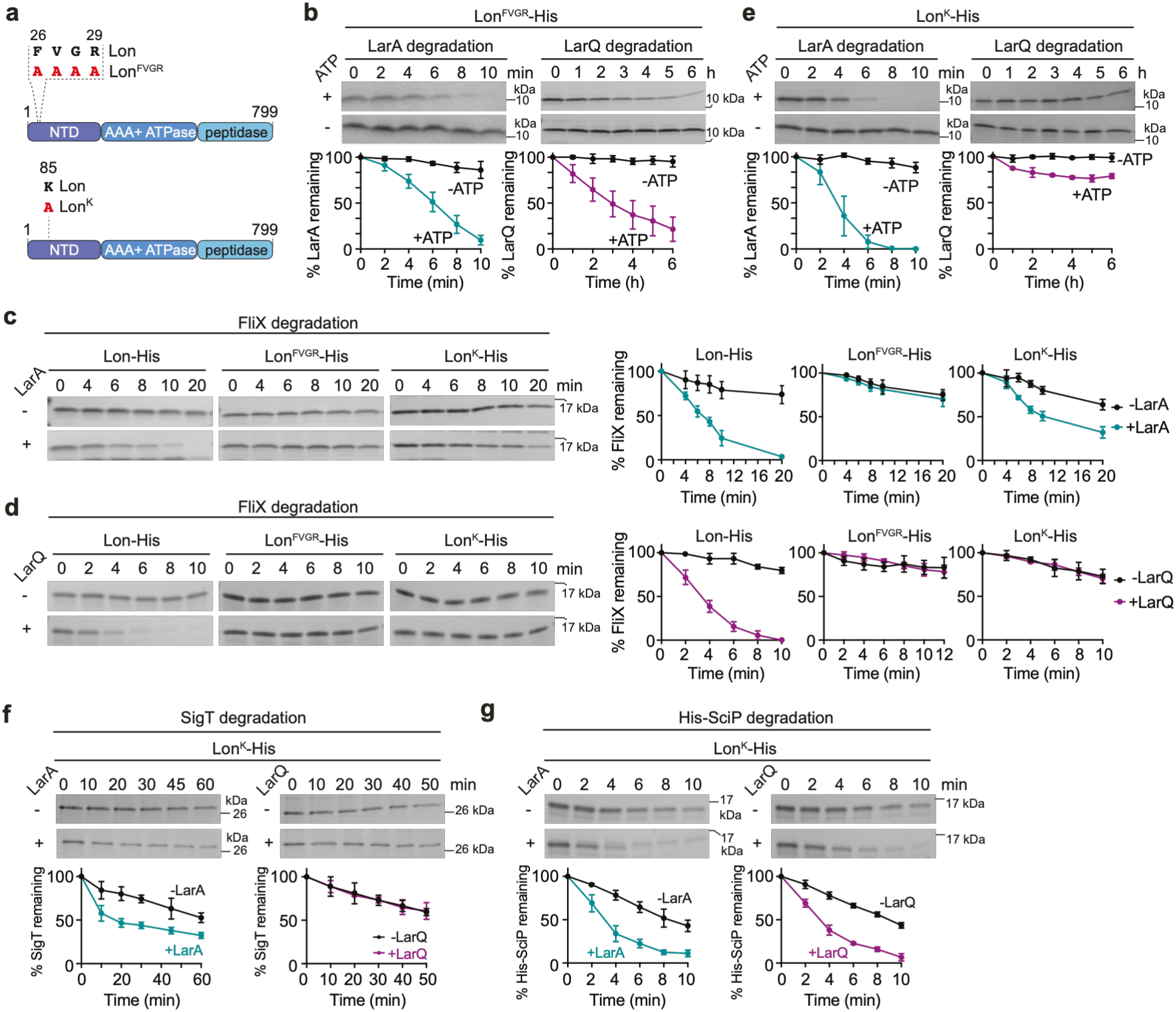
Lon variants carrying mutations in the N-terminal binding site are defective in regulation by LarA and LarQ. **a)** Schematic illustration of the analyzed Lon mutants with amino acid changes within the NTD binding site for LarA and LarQ; Lon^FVGR^ (F26A, V27A, G28A and R29A) Lon^K^ (K85A). **b)** *In vitro* degradation of LarA (left side) and LarQ (right side) by Lon^FVGR^-His. Reactions contained 2 µM LarA or 3 µM LarQ, respectively, 0.2 µM Lon^FVGR^-His hexamer with (+ATP) or without ATP regeneration system (ATP, creatine phosphate, creatine kinase [CK]). Quantifications showing LarA and LarQ protein levels (normalized to Lon^FVGR^-His levels) as mean values ± SD; *n* = 4 (LarA degradation) *n* = 3 (LarQ degradation) independent experiments. **c)** *In vitro* degradation of FliX by Lon-His, Lon^FVGR^-His or Lon^K^-His either in the absence of regulator or +LarA, respectively. Reactions contained 2 µM FliX, 0.2 µM Lon-His, Lon^FVGR^-His or Lon^K^-His hexamer and an ATP regeneration system (ATP, creatine phosphate, creatine kinase [CK]) as well as 2 µM LarA where indicated. Quantifications showing FliX protein levels (normalized to Lon variant levels) as mean values ± SD; *n* = 4 (Lon and Lon^FVGR^) *n* = 3 (Lon^K^) independent experiments. **d)** same as c) but without or with LarQ (3 µM) instead of LarA. *In vitro* degradation of FliX by Lon-His is reproduced from Figure 2 for comparison. Quantifications showing FliX protein levels (normalized to Lon variant levels) as mean values ± SD; *n* = 3 independent experiments. **e)** same as b) but with Lon^K^-His hexamer (0.2 µM) instead of Lon^FVGR^. Quantifications showing LarA and LarQ protein levels (normalized to Lon^K^-His levels) as mean values ± SD; *n* = 3 independent experiments. **f)** *In vitro* degradation of SigT by Lon^K^-His, either in the absence of regulator or with LarA (+LarA, left side) or with LarQ (+LarQ, right side), respectively. Reactions contained 2 µM SigT, 0.2 µM Lon^K^-His hexamer and an ATP regeneration system (ATP, creatine phosphate, creatine kinase [CK]) as well as 2 µM LarA or 3 µM LarQ where indicated. Quantifications showing SigT protein levels (normalized to Lon^K^-His levels) as mean values ± SD; *n* = 3 independent experiments. **g)** same as f) but *in vitro* degradation of His-SciP (2 µM) instead of SigT. Quantifications showing His-SciP protein levels (normalized to Lon^K^-His levels) as mean values ± SD; *n* = 3 independent experiments.

The AlphaFold3 predicted models indicate lysine residue 85 of Lon (K85), located outside the predicted histidine-residue binding pocket, as a potentially important residue for the Lon-regulator interaction. In the AlphaFold3 models, K85 is predicted to interact with multiple residues in both LarA and LarQ (**Fig. 4b-c**). To experimentally assess the contribution of K85, we purified a Lon variant (Lon^K^) in which K85 was substituted with alanine (**Fig. 5a**). Lon^K^ degraded LarA with kinetics similar to wild type Lon and Lon^FVGR^ (**Fig. 5e**)^12^. Interestingly however, LarQ degradation was notably impaired by the K85A mutation (**Fig. 5e**). Consistent with reduced interaction between Lon^K^ and LarQ, Lon^K^ could not be activated by LarQ as its presence failed to enhance degradation of FliX or SigT (**Fig. 5d, f)**. In contrast, LarA-induced stimulation of degradation by Lon^K^ was largely unaffected (**Fig. 5c, f, g)**. Surprisingly, degradation of His-SciP by Lon^K^ was enhanced by both LarA and LarQ (**Fig. 5g**), suggesting that although the K85A mutation strongly impairs LarQ-dependent regulation, residual interaction with LarQ may be sufficient to promote the degradation of certain substrates.

Together, these results suggest that residues involved in forming the histidine binding-pocket (F26– R29) are critical for activation of Lon by both LarQ and LarA, whereas K85 appears to be specifically important for efficient interaction of Lon with LarQ, possibly by contributing to positioning or stabilizing LarQ in an orientation that facilitates productive engagement with Lon.

### The C-terminal histidine and additional residues of LarQ and LarA are critical for Lon interaction and regulation

Having established that both regulators engage Lon via the same binding site with a central pocket, we next focused on identifying residues within the regulator proteins that play important roles in Lon binding and activation. For both regulators, the C-terminal histidine, as well as several adjacent residues within the unstructured tails, are predicted to form multiple bonds with residues of the rims of the N-terminal binding pocket of Lon (**Fig. 4b-c**, **Fig. 6a-b**). Additional interactions were predicted between Lon´s K85 and D81 and internal sites within both LarQ and LarA, while LarQ was also predicted to form interactions between its N-terminus and residues 74–78 of Lon. Consistent with these predictions, large regions encompassing the C-termini of both regulators, as well as additional internal regions, more specifically residues 6–37 of LarQ and 16–35 of LarA, were protected from HDX upon co-incubation with Lon^EQ^ (**Fig. 6c-d**, **Fig. S9**).

**Figure 6.**
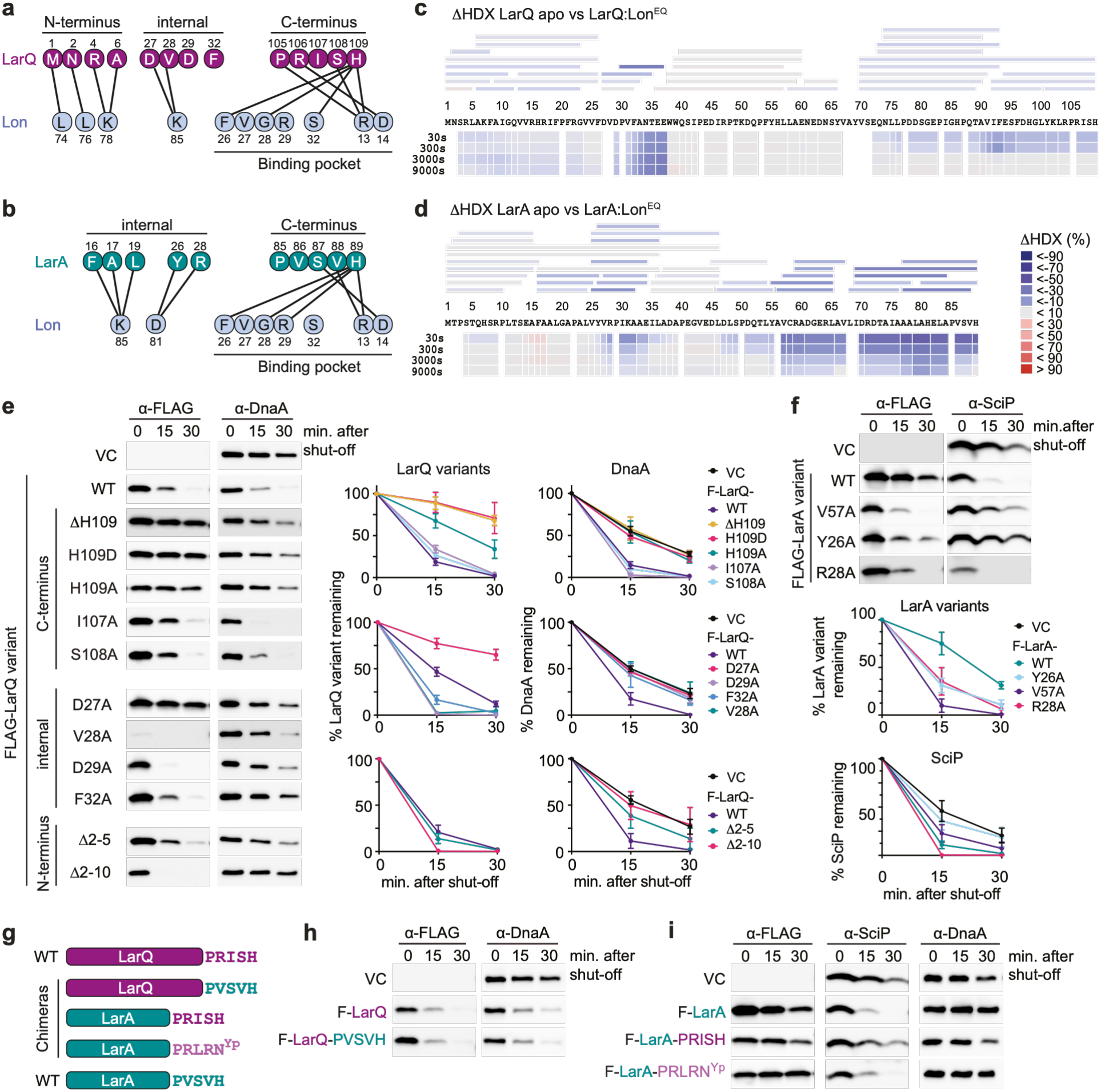
Mutational analysis of LarQ and LarA reveals residues important for function. **a)** Schematic overview of the residues of LarQ (magenta circles) and Lon (blue circles) predicted to interact in the AlphaFold3 predicted interaction model (Lon 1-115 and LarQ, see also Figure 4c). **b)** same as a) but LarA (teal circles) instead of LarQ (see also Figure 4b). **c)** Differential HDX (ΔHDX) of LarQ alone vs LarQ + Lon^EQ^ (molar ratio 1:1) plotted as heat map visualizing differences in deuterium uptake of LarQ-derived peptides between the samples at the different time points. Analyzed peptides are shown as bars above the heatmap, color-coded to the average deuterium uptake over all time points for each peptide. **d)** same as c) but differential HDX (ΔHDX) of LarA alone vs LarA + Lon^EQ^ (molar ratio 1:1). **e)** Immunoblots showing *in vivo* stability of 3xFLAG-tagged LarQ variants (α-FLAG) and DnaA (α-DnaA) in wild type cells harboring an empty vector (VC) or *P_xyl_*-*3xFLAG-* plasmids carrying *larQ* (WT) or *larQ* mutant variants as indicated. Graphs show the mean values ± SD of LarQ variant levels (left; *n* = 3, except *n* = 4 *F-larQS108A*, biologically independent samples) and of DnaA levels (right; *n* = 3, except *n* = 4 *F-larQS108A*, biologically independent samples). **f)** Immunoblots showing *in vivo* stability of 3xFLAG-tagged LarA variants (α-FLAG) and SciP (α-SciP) in wild type cells harboring an empty vector (VC) or *P_xyl_*-*3xFLAG-* plasmids carrying *larA* (WT) or mutant variants as indicated. Graphs show the mean values ± SD of LarA variant levels (*n* = 3 biologically independent samples) and of SciP levels (*n* = 3 except *n* = 2 for *F-larAR28A*, biologically independent samples). **g)** Illustration of chimeric LarQ and LarA variants analyzed in h) and i). Residues at the C-terminus of LarQ, P105 to H109 (PRISH; WT) were exchanged with residues of LarA at the corresponding positions generating chimera LarQ-PVSVH (R106V, I107S, S108V). Residues at the C-terminus of LarA, P85 to H89 (PVSVH; WT) were exchanged with the residues of LarQ at the corresponding positions generating the LarA-PRISH chimera (V86R, S87I, V88S). For the LarA-PRLRN^Yp^ chimera, the final 4 residues of LarA were exchanged with the residues at the corresponding positions in *Y. pestis* HspQ (V86R, S87L, V88R and H89N). **h)** Immunoblots showing *in vivo* stability of 3xFLAG-tagged LarQ variants (α-FLAG) and DnaA (α-DnaA) in wild type cells harboring an empty vector (VC) or plasmids carrying *P_xyl_*-*3xFLAG-larQ* (WT) or *P_xyl_*-*3xFLAG-larQ-PVSVH* (F-LarQ-PVSVH), respectively. **i)** Immunoblots showing *in vivo* stability of 3xFLAG-tagged LarA variants (α-FLAG), SciP (α-SciP) and DnaA (α-DnaA) in wild type cells harboring an empty vector (VC) or plasmids carrying *P_xyl_*-*3xFLAG-larA* (WT), *P_xyl_*-*3xFLAG-larA-PRISH* (F-LarA-PRISH) or *P_xyl_*-*3xFLAG-larA-PRLRN^Yp^* (F-LarA-PRLRN^Yp^), respectively.

Previous mutational analyses of the five C-terminal residues of LarA demonstrated that these residues play critical roles in its regulatory interaction with Lon^12^. Similarly, the C-terminus of *Y. pestis* HspQ, although sequence-divergent from that of LarQ (**Fig. S1**), was shown to be essential for its interaction with Lon^13^. To assess the functional importance of specific residues within LarQ, we generated LarQ mutants and evaluated their effects on LarQ degradation and LarQ-dependent DnaA degradation using *in vivo* degradation assays (**Fig. 6e**). Removal or substitution of the C-terminal histidine residue, H109, with aspartate or alanine, H109D and H109A, completely abolished both LarQ degradation and its ability to stimulate DnaA degradation, whereas alanine substitutions of the neighboring residues S108 and I107 did not impair either LarQ degradation or its regulatory function. Similar to the effects caused by mutation of H109, alanine substitution of the internal residue D27, which is predicted to interact with K85, stabilized LarQ and abolished its regulatory activity. Other mutations within the D27–F32 region likewise abolished the regulatory effect of LarQ while still permitting LarQ degradation (**Fig. 6e**). Substitution of V28 resulted in strong destabilization of LarQ, suggesting that this residue may be important for proper protein folding. To assess the contribution of N-terminal residues of LarQ, we generated truncations lacking either residues 2–5 or 2–10. Although both mutants remained susceptible to degradation (**Fig. 6e**), they exhibited either partially impaired or no ability to enhance DnaA degradation.

Together, these mutational analyses strongly support the HDX-MS data and validate the AlphaFold3 predictions, identifying the C-terminal histidine of LarQ as a key determinant of its interaction with Lon, with additional contributions from the internal D27–F32 region and the N-terminal residues 1–6. The findings demonstrate the importance of LarQ’s C-terminus and the internal residues in its interaction with Lon, highly consistent with previously published data for *Y. pestis* HspQ^13^.

Previous data showed that substitution of the C-terminal histidine of LarA with aspartate (H89D) strongly diminished both LarA degradation and its regulatory function^12^. However, the effects of removing this histidine or substituting it with alanine had not been tested. As in the case of LarQΔH109, we found that LarAΔH89 was completely stabilized and defective in stimulating Lon-mediated degradation of the substrate SciP (**Fig. S10a**). Interestingly, substitution of H89 with alanine was tolerated, possibly due to additional interactions involving the adjacent residues S87 and V88.

In addition to the C-terminal region, two additional internal regions within LarA showed greater protection from HDX upon incubation with Lon^EQ^. One of these regions encompassed residues V57 and A66, which had recently been suggested to participate in the binding of substrates, such as SciP, thereby promoting their local unfolding and subsequent degradation^30^. In our *in vivo* assay, substitution of V57 with alanine, tyrosine, or threonine indeed diminished its regulatory effect on SciP and DnaA degradation (**Fig. 6f**, **Fig. S10b**). However, these mutants were also strongly destabilized, suggesting that V57 may be needed for proper folding and overall stability of LarA, thus making it difficult to determine its potential regulatory contribution. A second internal region of LarA protected from HDX spanned residues 26-32, with Y26 and R28 predicted by AlphaFold to form interactions with D81 of Lon (**Fig. 6b**), which similarly to K85 is located outside the histidine binding pocket. Consistent with a role for Y26 in stabilizing the interaction between LarA and Lon, the Y26A mutant was defective in enhancing SciP degradation and reducing DnaA degradation, while retaining stability similar to that of wild-type LarA. In contrast, the R28A substitution did not affect the regulatory function of LarA (**Fig. 6f**). Collectively, these results demonstrate that, similar to LarQ, the regulatory effect of LarA is mediated largely through its C-terminal region and further supported by additional internal residues, such as Y26.

Given the striking similarity in how LarA and LarQ engage the binding pocket in the Lon NTD with their C-terminal residues, we asked whether their C-terminal degron sequences could be exchanged to generate functional chimeric regulators (**Fig. 6g**). Indeed, replacing the native LarQ degron, PRISH, with the LarA degron, PVSVH, resulted in a LarQ chimera with wild-type-like behavior, both in terms of LarQ degradation and its ability to stimulate DnaA degradation (**Fig. 6h**). Interestingly, the reciprocal swap was not tolerated. LarA carrying the LarQ degron, PRISH, was stabilized and failed to stimulate SciP degradation, and it also had no effect on DnaA degradation (**Fig. 6i**). Surprisingly, replacing the LarA degron, PVSVH, with the *Y. pestis* HspQ degron, PRLRN, restored the ability to stimulate SciP degradation while simultaneously stabilizing the protein (**Fig. 6i**). Conversely, replacing the LarA degron with the strong degron SYPIIH of the *Y. pestis* Lon substrate Y2853^13^ restored LarA’s own Lon-dependent degradation but did not restore its ability to enhance SciP degradation (**Fig. S11**).

Together, these data show that the C-terminal degron of LarA and LarQ determines, at least in part, how efficiently Lon recognizes and degrades these regulators, but it does not solely encode their regulatory activity. Instead, degron sequence and the structural context of the regulator together determine Lon engagement, regulator stability, and substrate-degradation activity. The result for the LarA chimeras further shows that regulator turnover and regulator-mediated substrate degradation are mechanistically separable.

## Discussion

This study uncovers the YccV domain protein LarQ as a novel regulator of Lon in *C. crescentus* and reveals both striking similarities and important differences compared to the previously identified Lon regulator LarA^12^. To our knowledge, *C. crescentus* is currently the only organism known to encode multiple endogenous Lon regulator proteins and although LarQ and LarA are structurally distinct proteins, both bind the same regulatory site within the Lon NTD. Strikingly, despite their similar mode of Lon interaction they affect different yet overlapping groups of Lon substrates. Together, our findings establish the Lon NTD as a regulatory hub through which structurally distinct factors can tune substrate-specific proteolysis and provide a mechanism for dynamically modulating Lon activity in response to different cellular conditions (**Fig. 7a**).

**Figure 7.**
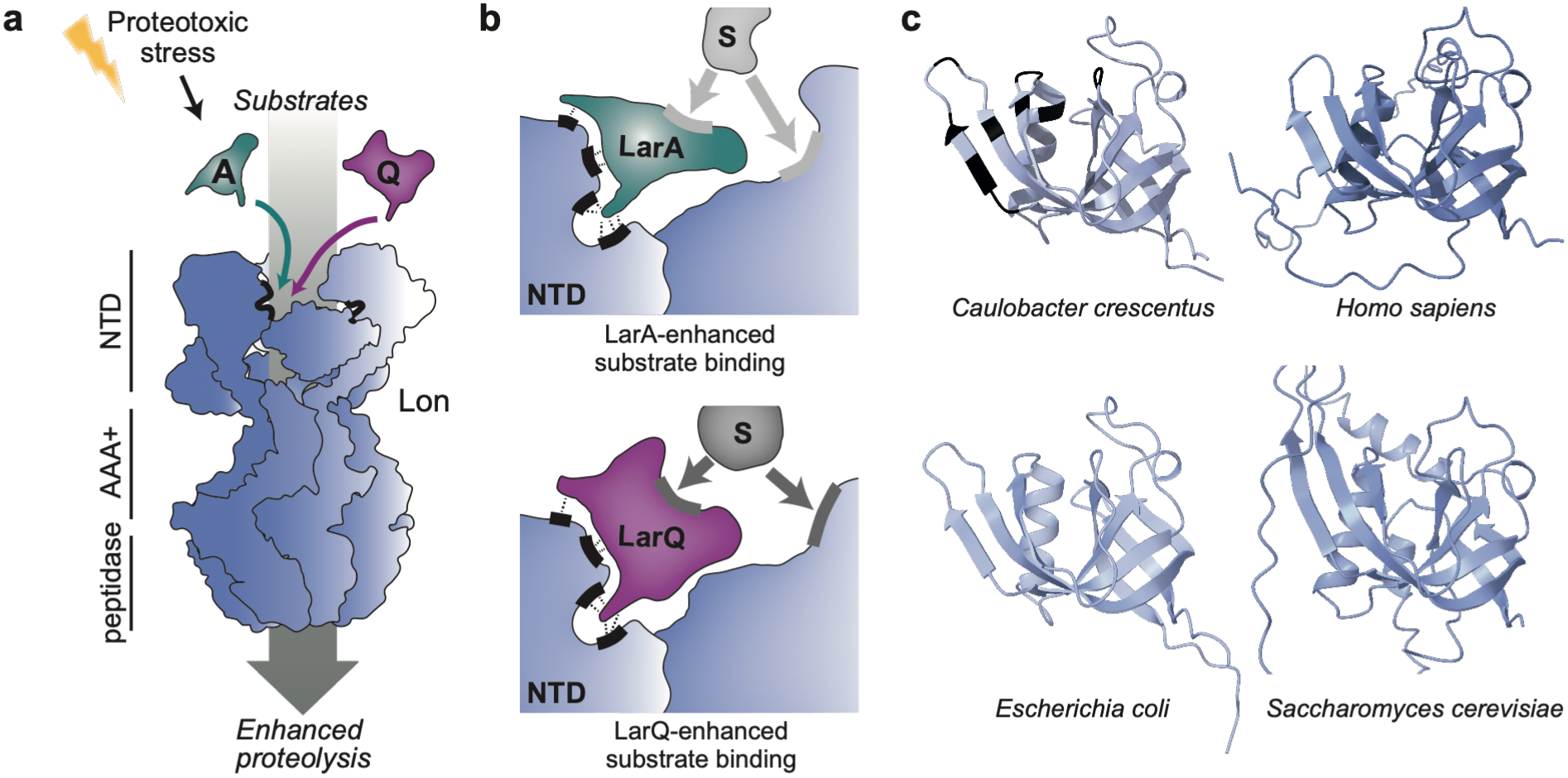
LarA and LarQ regulate Lon proteolysis by binding to a common structurally conserved site in the Lon NTD. **a)** Schematic illustration of *C. crescentus* Lon (NTD, N-terminal domain; AAA+, ATPase domain; peptidase, proteolytic domain) and its structurally distinct regulators LarA and LarQ. LarA expression is induced by proteotoxic stress while LarQ is constitutively expressed. Both regulators bind to the same site within the Lon NTD (arrows). **b)** Binding of LarA and LarQ to Lon induces enhanced Lon substrate binding directly on Lon or via interaction with the respective regulatory protein. **c)** Alphafold3 predicted structural models of the globular NTD of Lon homologs from different species. Shown are *C. crescentus* Lon (residues 1-115, marked in black are the residues involved in the AlphaFold3 predicted interactions with LarA and LarQ, respectively, see Figure 4f and g), *E. coli* Lon (residues 1-120), *Saccharomyces cerevisiae* Pim1 (residues 175-385), *Homo sapiens* LONP1 (residues 106-281).

Although LarQ and LarA engage Lon through the same regulatory site, they are not functionally redundant. Their abundance is tightly controlled and reflects distinct physiological cues. LarA is a heat shock protein that is present at low levels under non-stress conditions but strongly accumulates upon exposure to heat and other proteotoxic stresses^12^. In contrast, LarQ is constitutively expressed and is not part of the heat shock response (**Fig. 1d-f**). Thus, due to their specific expression profiles, LarQ and LarA likely engage the NTD regulatory site under different physiological conditions, providing distinct regulatory inputs into Lon proteolysis.

Our data further suggest that LarQ and LarA binding to the Lon NTD results in different regulatory outcomes. Particularly striking is the opposing effect of LarQ and LarA on the degradation of DNA replication initiator protein DnaA: while LarQ stimulates DnaA degradation, LarA inhibits it *in vivo*. DnaA is a well-characterized Lon substrate in *C. crescentus*^5,31,32^, and, intriguingly*, E. coli* HspQ, a LarQ homolog, was originally identified as a factor required for efficient degradation of the temperature-sensitive DnaA508 protein at elevated temperature^33^, which was later shown to be Lon-dependent^13^. Our finding that LarQ stimulates DnaA degradation in *C. crescentus* therefore suggests that the functional connection between YccV-family proteins and DnaA proteolysis may be conserved among bacteria.

Interestingly, although LarA does not affect DnaA degradation by Lon *in vitro*^12^, it slows DnaA degradation *in vivo* (**Fig. 3f**). This discrepancy may reflect an indirect effect of LarA-mediated redistribution of Lon activity towards other substrates. More specifically, LarA strongly promotes the degradation of substrates such as SciP, FliX or CheD both *in vivo* and *in vitro*, potentially increasing their access to Lon binding sites and thereby limiting DnaA access to Lon. The accumulation of additional substrates in response to LarA and LarQ overexpression may likewise arise indirectly from this redistribution of substrate selectivity. Thus, rather than simply switching Lon globally between active and inactive states, LarA and LarQ appear to reprogram Lon’s substrate preferences by altering the relative access of competing substrates to Lon, providing a mechanism to broadly reprogram substrate degradation in response to physiological conditions.

Our work further refines the mechanisms by which LarA and LarQ enhance substrate degradation. *In vitro*, both regulators appear to act exclusively as activators of substrate degradation, and the majority of Lon substrates tested to date respond to the presence of LarA and LarQ. Enzyme kinetics indicate that, for some substrates, the primary effect of regulator binding is an increase in the apparent affinity of Lon for the substrate (**Fig. 2e**), whereas for others this is accompanied by an increase in *V_max_*, reflecting enhanced proteolytic capacity^12^. These differences suggest that LarA and LarQ may modulate Lon through substrate-dependent mechanisms, with changes in substrate binding and catalytic activity contributing to different extents depending on the substrate.

Previous work on LarA proposed that regulator binding induces a conformational change in Lon that shifts the protease towards a more active state^12^. However, our HDX-MS analysis did not reveal substantial changes in hydrogen-deuterium exchange outside the NTD upon binding of either LarA or LarQ. Although more subtle or transient structural changes may not be captured by our approach, our data do not support a major global rearrangement of Lon upon regulator binding. An alternative model has recently been proposed in which LarA acts directly on substrates by promoting their local unfolding^30^. However, the underlying experiments were performed using an isolated NTD construct lacking both the AAA+ and peptidase domains and direct evidence for regulator-induced substrate unfolding remains lacking. Nevertheless, the possibility that LarA- and LarQ-dependent regulation involves direct interactions between the regulators and their substrates is intriguing and warrants further investigation.

Based on previous findings and our new data, we propose a refined model in which binding of LarA and LarQ to the conserved binding site within the Lon NTD promotes the formation or exposure of additional substrate-binding surfaces on Lon (**Fig. 7b**). Importantly, these surfaces may differ depending on the bound regulator and could comprise regions contributed by both the regulator and Lon, thereby creating extended substrate binding interfaces that enhance substrate engagement. This model is consistent with the observed LarA- and LarQ-induced changes *K_m_* and with our finding that residues within internal regions of both LarA and LarQ are required for their regulatory activity. Thus, LarA and LarQ may differentially shape how different substrates engage with Lon.

The high degree of structural conservation of the globular Lon NTD, including the central regulatory site engaged by LarA and LarQ (**Fig. 7c**), across the three domains of life raises the possibility that this region represents a broadly conserved regulatory platform for Lon. We propose that, beyond *C. crescentus*, the NTD regulatory site may serve as a docking platform for additional, as-yet-unidentified regulatory proteins that tune Lon substrate engagement in response to cellular conditions. Consistent with this possibility, the same region of the Lon NTD has previously been identified as a part of the allosteric binding site for the SulA degron^34^, a well-characterized Lon substrate and cell division inhibitor in *E. coli* and other bacteria^6^. Moreover, a recent study of the yeast mitochondrial Lon protease, known as Pim1, reported that trimers of Mrx6 and Mam33 form a subcomplex with the Pim1 NTD, thereby regulating Pim1 substrate selectivity, although the precise binding site of the Mrx6-Mam33 complex on the Lon NTD remains to be experimentally mapped^35^. Thus, the conserved Lon NTD, and especially the herein described regulatory site, may represent a general regulatory hub at which substrate recognition and regulatory inputs converge. Identifying additional factors that exploit this conserved interface will be important for establishing whether the regulatory mechanism represents a general principle governing Lon proteolysis across diverse organisms.

## Methods

### Strains, plasmids and oligonucleotides

All bacterial strains, plasmids and oligonucleotides used in this study are listed in Supplementary Tables S1, S2 and S3, respectively.

### Plasmid constructions

Detailed descriptions of how plasmids for protein expression and for expression *in vivo* were constructed can be found in the Supplementary Methods section.

### Bacterial growth conditions

*C. crescentus* strains were routinely grown at 30°C on solid PYE medium agar or in liquid PYE medium while shaking at 200 rpm and, if necessary, regularly diluted to assure growth in the exponential phase. Growth media were supplemented with xylose (0.3% final) when indicated. Antibiotics in selective media were used at following concentration (concentration in liquid/solid media as µg/ml): gentamycin (0.625/5), oxytetracycline (1/2), kanamycin (5/25), spectinomycin (25/400). Experiments were generally performed in the absence of antibiotic when using strains in which the resistance cassette was integrated into the chromosome.

*E. coli* strains for cloning purposes were grown at 37°C using LB medium plates or LB liquid medium. *E. coli* strains for protein expression were grown using LB medium (ER2566, BL21(DE3)/pLysS) or LBON/2xYTON (BL21-SI/pCodonPlus). If necessary, media was supplemented with antibiotics at following concentrations (concentration in liquid/solid media as µg/ml): ampicillin (100/50), gentamycin (15/20), kanamycin (30/50), oxytetracycline (12/12), chloramphenicol (20/40).

### Quantitative proteomics analysis

To analyze proteome-wide changes after overexpression of F-LarA, F-LarQ and untagged LarQ, wild type (WT) cells harboring plasmids for xylose-inducible overexpression of 3xFLAG-tagged LarA (pDJO307), 3xFLAG-tagged LarAD5 (pDJO374), 3xFLAG-tagged LarQ (pDJO690), 3xFLAG-tagged LarQD5 (pDJO725) or untagged LarQ (pDJO876) as well as the empty vector (pBX-MCS-4; vector control) were cultured. To obtain three biological replicates, cells from three independent cultures each, growing in exponential phase, were treated with xylose (final conc. 0.3%) for 2 hours and subsequently harvested by centrifugation at 4 °C.

The cell pellets were washed with ice cold ddH_2_O, snap frozen with liquid nitrogen, and stored at −80 °C. Protein digestion, TMT isobaric labeling and the mass spectrometry analysis were performed by the Clinical Proteomics Mass Spectrometry facility, Karolinska Institute/Karolinska University Hospital/Science for Life Laboratory using a TMTpro 18 plex labeling procedure.

Analysis of the quantitative proteomics data was performed in RStudio using R (v 4.5.1). Prior to the comparative analysis, sample quality was assessed by PCA (Principal component analysis) to visualize clustering to identify potential outliers and density plots to verify correct normalization. To obtain the differential protein abundances between the samples, normalized TMT ratios were analyzed using a limma pipeline in which linear models were fitted to the expression data. Contrasts between the experimental conditions and control conditions were defined and t-statistics were applied. Resulting p-values were adjusted to control for the false discovery rate (FDR). Volcano plots visualizing the comparison between conditions were created using GraphPad Prism.

### Immunoblot analysis

For whole cell extract analysis, 1 mL culture samples were collected after the indicated treatments and time points, and cell pellets were obtained by centrifugation. Cell pellets were resuspended in appropriate amounts of 1x SDS sample buffer, to ensure normalisation of the samples by units OD_600_ of the cultures. Samples were boiled at 98°C for 10 min and frozen at −20 °C until further use.

Thawed samples were separated by SDS-PAGE using Mini-PROTEAN® TGX Stain-Free™ gels (usually 4-20%, Bio-Rad) and subsequently transferred to nitrocellulose membranes by a semi-dry blotting procedure as per manufacturer guidelines. The protein gels and membranes were imaged using a ChemiDoc Imager (Bio-Rad) before and after the transfer, respectively, to assess equal loading of total protein as well as the quality of the transfer.

Membranes were blocked for 1 h at room temperature or overnight at 4°C in 10% skim milk powder in TBS and protein levels were detected using the following primary antibodies and dilutions in 3% skim milk powder in TBS-Tween (TBST): anti-DnaA^5^ (1:5000), anti-FLAG M2 antibody (1:1000; Sigma, #F1804-1MG), anti-SciP^36^ (1:2000), anti-LarA^12^ (1:250) anti-LarQ (1:400, this study) anti-RpoH (1:5000, gifted by F. Narberhaus). Secondary antibodies, 1:5000 dilutions of anti-rabbit or anti-mouse HRP-conjugated antibodies (Thermo Fisher Scientific), and SuperSignal Femto West (Thermo Fisher Scientific) were used to detect primary antibody binding. Immunoblots were scanned using a ChemiDoc (Bio-Rad) system with BioRad ImageLab 5.1/6.1.0 software or a LI-COR Odyssey Fc system with LI-COR Image Studio 5.2.5 software. Relative signal intensities were quantified using the Image Lab software package (Bio-Rad ImageLab 5.1/6.1) or ImageJ.

### *In vivo* degradation assay

To analyze protein stability *in vivo*, protein synthesis was shut off by addition of chloramphenicol (100 μg/mL final). Samples were subsequently taken at the indicated time points and snap frozen in liquid nitrogen before preparation for analysis by immunoblotting. When needed, the expression of 3xFLAG tagged LarQ or LarA and their derivatives was induced by addition of xylose to the cultures, usually 1 hour prior to chloramphenicol addition.

### Protein purification

LarA, FliX, His-SciP, Lon-His, and Lon^EQ^ were purified as described in Omnus et al.^12^ with the following adjustments. Purification of tagged proteins and tag depletion were achieved by binding to 3 mL (=1.5 mL bed volume) pre-equilibrated HisPur Cobalt Resin from (Thermo Fisher Scientific, 89965). Following the crude purification of Lon^EQ^, a HiTrap Q HP 1 mL column (Cytiva, purchased on VWR: 29-0513-25) was used in an ÄKTA FPLC system system at a flow rate of 1 mL/min. LarQ, CCNA_02516 and CheD (CCNA_00447) were purified analogously to LarA as described previously^12^ and Lon^FVGR^-His and Lon^K^-His were purified analogously to Lon-His as described previously^12^. SigT was purified as described^26^, but without the refolding step.

### LarQ antibody production

Antibodies were produced by Davids Biotechnologie GmbH using purified LarQ (CCNA_01685) conjugated to a carrier as an antigen. Polyclonal antiserum was generated in one rabbit by five immunizations. Subsequently, the serum was affinity purified to yield antigen specific antibodies.

### *In vitro* degradation assay

*In vitro* degradation assays were performed as described previously^4,12^. The reaction was carried out in Lon reaction buffer (25 mM Tris-HCl pH 8.0, 100 mM KCl, 10 mM MgCl2, 1 mM DTT) employing 0.75 µM or 1.2 µM (0.125 µM or 2 µM Lon_6_,) Lon-His or its mutant variants, 3 or 4 µM substrate (if not stated otherwise) and an ATP regeneration system (4 mM ATP, 15 mM creatine phosphate, 75 µg/mL creatine kinase). The reaction mix and the ATP regeneration system were prepared separately and pre-warmed to 30°C. The reaction was started by adding the ATP regeneration system to the reaction mix. Samples were taken at indicated time points and quenched by 1 vol. 2× SDS loading buffer or 2× Tricine loading buffer (200 mM Tris-HCl, pH6.8, 2% SDS, 40% glycerol, 0.04% Coomassie Brilliant Blue G-250, 2% β-mercaptoethanol) and snap frozen in liquid nitrogen. Samples were heated at 65°C for 10 min and separated by SDS-PAGE (Bio-Rad 4–20% Mini-PROTEAN® TGX Stain-Free™ protein gel) or Tris-Tricine based SDS-PAGE (16% Mini-PROTEAN® Tris-Tricin gel), visualized by InstantBlue protein stain (Expedeon) or ReadyBlue (Sigma-Aldrich) and quantified using Bio-Rad ImageLab 6.0.1. Substrate levels were normalized to Lon or creatine kinase (CK) levels.

### Analysis of *in vitro* degradation rates

Degradation rates were determined in RStudio using R (v 4.5.1) and nonlinear regression implemented by the nlsLM function from the minpack.lm package. Model quality was assessed through visual inspection, comparison of Akaike’s Information Criterion (AIC) values and inspection of the fitted parameter estimates.

For Figure 2d, FliX degradation rates were determined as a function of LarQ or LarA concentration and analyzed by fitting the experimental data to Eq. (1) which was derived from Eq. 7 of Walsh et al.^37^. Initial parameter estimates were selected based on the experimental data and optimized during nonlinear regression.

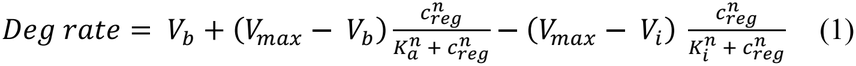

The parameters of Eq. (1) are defined as following: Deg rate = degradation rate of substrate, c_reg_ = concentration of regulator, V_b_ = baseline rate in absence of regulator, V_max_ = maximum rate, V_i_ = residual rate under inhibitory influence, K_a_ = half maximum activation, K_i_ = half maximum inhibitory constant and n = Hill coefficient.

For Figure 2e, the degradation rates of FliX were determined as a function of FliX concentration and analyzed by fitting to a standard Michaelis-Menten equation (2).

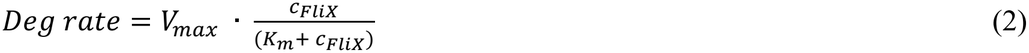

### Native mass spectrometry

Purified Lon^EQ^ (8 µM), and LarQ (110 µM) were buffer exchanged into 200 mM ammonium acetate pH 8.0, using Zeba Spin desalting columns, 7k MWCO (Thermo Fisher Scientific, USA). Individual samples were analyzed at concentrations of 8 µM (LonEQ) and 10 µM (HspQ), and complexes were formed by mixing both proteins at an equimolar ratio (7 µM each). Samples were introduced into the mass spectrometer using nano ESI capillaries for mass spectrometry (Thermo Fisher Scientific, USA). Mass spectra were acquired on a Waters Synapt G1 travelling wave ion mobility mass spectrometer modified for high-mass analysis (MS Vision, NL) equipped with an offline nanospray source. The capillary voltage was set to 1.5 kV, the sample cone voltage 150 V, the source pressure was 8 mbar, the ion trap voltage 40 V, and the source temperature was maintained at 30 °C. Mass spectra were visualized using MassLynx 4.1 (Waters, UK) and MaCSED (http://benesch.chem.ox.ac.uk/resources.html) was used for assigning the charge sates and mass errors to the spectra.

### Structure predictions

Structures of Lon, LarA, LarQ, as well as Lon:LarA and Lon:LarQ complexes were predicted using AlphaFold3 (www.alphafoldserver.com). The resulting predictions were analyzed and visualized with UCSF ChimeraX, version 1.8.

### Sequence alignment of YccV domain protein orthologues

The alignment of amino acid residue sequences of LarQ and its YccV domain homologs from different species was created using EMBL-EBI Multiple Sequence alignment tool MUSCLE^38^ and visualized using Jalview^39^. Amino acid sequences were retrieved from UniProt.

### Statistical analysis

Data are shown as arithmetic means, error bars represent standard deviations (SD) and the sample sizes are stated in the corresponding figure legends. GraphPad Prism 9.4.1 and Microsoft Excel 2016 were used for data visualization and analysis. Statistical analysis was done in R (v4.2.1) using the rstatix package (v0.7.0).

### Hydrogen–deuterium exchange mass spectrometry (HDX-MS)

All reagents were procured from Sigma Aldrich, pH measurements were made using a SevenCompact pH-meter equipped with an InLab Microelectrode (Mettler-Toledo), and a 4-point calibration (pH 2,4,7,10) was made prior to all measurements.

The HDX-MS analysis was made using automated sample preparation on a LEAP H/D-X PAL™ platform (Trajan Scientific and medical) interfaced to an LC-MS system, comprising an Ultimate 3000 micro-LC coupled to an Orbitrap Q Exactive Plus MS (Thermo Scientific).

In two separate experiments, the HDX-MS runs were performed for Lon apo state, LarA apo state and Lon:LarA interaction states with a molar ratio of 1:1, as well as Lon apo state, LarQ apo state and Lon:LarQ interaction states with a molar ratio of 1:1, and triplicate samples were run. 3 µl HDX samples were diluted with 27 µl or 25 µl HEPES-buffer (50 mM HEPES, 50 mM KCl, 1 mM DTT), pH 7.5, or HDX labeling buffer of the same composition prepared in D_2_O, pH_(read)_ 7.1. The HDX labeling was carried out for t = 0s, 30s, 300s, 3000s, and 9000s at 4°C. The labeling reaction was quenched by dilution of 28 µl labeled sample with 28 µl of 1% TFA, 0.4 M TCEP, 4 M urea, pH 2.5 at 1°C, 55 µl of the quenched sample was directly injected and subjected to online pepsin digestion at 4 °C (in-house immobilized pepsin column, 2.1 x 30 mm). The online digestion and trapping were performed for 4 minutes using a flow of 50 µL/min 0.1 % formic acid (FA), pH 2.5. The peptides generated by pepsin digestion were subjected to on-line SPE on a PepMap300 C18 trap column (1 mm x 15mm) and washed with 0.1% FA for 60s. Thereafter, the trap column was switched in-line with a C18 reversed-phase analytical column, Hypersil GOLD, particle size 1.9 µm, 1 x 50 mm, and separation was performed at 1°C using a gradient of 5-50 % B over 8 minutes, and then from 50 to 90% B for 5 minutes, the mobile phases were 0.1 % formic acid (A) and 95 % acetonitrile/0.1 % formic acid (B). Following the separation, the trap and column were equilibrated at 5% organic content, until the next injection. The needle port and sample loop were cleaned three times after each injection with mobile phase 5% MeOH/0.1% FA, followed by 90% MeOH/0.1% FA and a final wash of 5% MeOH/0.1% FA. After each sample and blank injection, the Pepsin column was washed by injecting 90 µl of pepsin wash solution 1% FA /4 M urea /5% MeOH. In order to minimize carry-over a full blank was run between each sample injection. Separated peptides were analyzed on a Q Exactive Plus MS, equipped with a HESI source operated at a capillary temperature of 250 °C with sheath gas 12, Aux gas 2, and sweep gas 1 (au). For HDX analysis MS full scan spectra were acquired at 70K resolution, AGC 3e6, Max IT 200 ms, and scan range 300-2000. For identification of generated peptides separate undeuterated samples were analyzed using data-dependent MS/MS with HCD fragmentation. A summary of the HDX experimental details is provided in Supplementary Table S4.

### HDX-MS data analysis

PEAKS Studio X Bioinformatics Solutions Inc. (BSI, Waterloo, Canada) was used for peptide identification after pepsin digestion of undeuterated samples. The search was done on a FASTA file with sequences of both proteins, Lon and LarA or Lon and LarQ, respectively, the search criteria were a mass error tolerance of 15 ppm and a fragment mass error tolerance of 0.05 Da, allowing for fully unspecific cleavage by pepsin. Peptides identified by PEAKS with a peptide score value of -log_10_ (P) > 25 and no modifications were used to generate a peptide list containing peptide sequence, charge state, and retention time for the HDX analysis. HDX data analysis and visualization were performed using HDExaminer, version 3.1.1 (Sierra Analytics Inc., Modesto, US). The data from Lon-LarA interaction run were analyzed and compared to the apo state of Lon and with the apo state of LarA.

The data from Lon-LarQ interaction run were analyzed and compared to the apo state of Lon and with the apo state of LarQ. The analysis was made on charge states 1-6 for each peptide, allowed only for EX2 (with the exception when two envelopes that can be clearly observed on the mass spectrum, where analysis will be performed based on EX1), and the two first residues of a peptide were assumed unable to hold deuteration. Due to the comparative nature of the measurements, the deuterium incorporation levels for the peptic peptides were derived from the observed relative mass difference between the deuterated and non-deuterated peptides without back-exchange correction using a fully deuterated sample^40^. The presented deuteration data is the average of all high and medium confidence results. The allowed retention time window was ± 0.5 minutes. Heatmap settings were uncolored for proline, and heavy smoothing, and the difference heatmaps were drawn using automatically calculated significance based on replicate variance. The spectra for all time points were manually inspected; low-scoring peptides, obvious outliers, and any peptides with retention time correction that could not be made consistent were removed.

## Supporting information

Supplementary Information including Figures S1-S11 and Tables S1-S4

## Acknowledgements

We thank the current and previous members of the Jonas group for stimulating discussions, especially Matthias J. Fink for experimental advice. We also thank the Clinical Proteomics Mass Spectrometry facility, Karolinska Institute/ Karolinska University Hospital/ Science for Life Laboratory, the Swedish National Infrastructure for Biological Mass Spectrometry (BioMS) and the SciLifeLab, Integrated Structural Biology platform for support. Furthermore, we thank Justine Collier for kindly providing the larQ deletion strain, as well as Peter Chien and members of the Chien lab for the DnaA protein.

