## Supplementary Information including Figures S1-S11 and Tables S1-S4 for "Two distinct regulators modulate Lon-mediated proteolysis through a common binding site within the Lon N-terminal domain"

**Content:**

Supplementary Methods
Supplementary Figures S1-S11
Supplementary Tables S1-S4
Legends for Dataset S1
Supplementary References

### Supplementary Methods

#### Plasmid construction

##### Construction of plasmids for protein expression

**pDJO703 (pSUMO-YHRC containing *larQ* (CCNA_01685))**

The sequence coding for LarQ (CCNA_01685) was amplified with primers oDJO251 and oDJO252 using chromosomal *C. crescentus* NA1000 DNA as template, purified and cloned into pSUMO-YHRC using Gibson assembly[1]. Successful subcloning was confirmed by Sanger sequencing using primers T7 and T7 terminator.

**pML38 (pBAD33 containing $lon^{FVGR}$*-6xHis*)**

The plasmid for expression of the $Lon^{FVGR}$ mutant with four alanine substitutions (F26A, V27A, G28A, R29A) was generated by amplifying two overlapping fragments of the coding sequence from pBAD33-Lon6His introducing the mutations using primers oMJF09/oML35 and oML36/oML30. The two fragments were cloned into NdeI- and AleI-cut pBAD33-Lon6-His using Gibson Assembly. Before use, the plasmid was verified by Sanger Sequencing (Eurofins Genomics) using primers oMJF09, oMJF10, oML40 and oML41.

**pML191 (pBAD33 containing $lon^{K}$*-6xHis*)**

The plasmid for expression of the $Lon^{K}$ mutant with one alanine substitution (K85A) was generated by amplifying two overlapping fragments of the coding sequence from pBAD33-Lon6His introducing the mutation using primers oMJF09/oML143 and oML142/oML30. The two fragments were cloned into NdeI- and AleI-cut pBAD33-Lon6-His using Gibson Assembly. Before use, the plasmid was verified by Sanger Sequencing (Eurofins Genomics) using primers oMJF09, oMJF10, oML40 and oML41.

**pRET18 (pSUMO-YHRC containing CCNA_02516)**

The sequence coding for CCNA_02516 was amplified with primers oRET10 and oRET11 using chromosomal *C. crescentus* NA1000 DNA as template, purified and cloned into pSUMO-YHRC using Gibson assembly. Successful subcloning was confirmed by Sanger sequencing using primers T7 and T7 terminator.

##### pRET21 (pSUMO-YHRC containing *cheD*; CCNA_00447)

The sequence coding for CheD was amplified with primers oRET12 and oRET13 using chromosomal *C. crescentus* NA1000 DNA as template, purified and cloned into pSUMO-YHRC using Gibson assembly. Successful subcloning was confirmed by Sanger sequencing using primers T7 and T7 terminator.

#### Construction of replicating plasmids for expression *in vivo*

All pBX-MCS-4 derivative plasmids were sequenced before use using primers M13-for and Pxyl-for. *C. crescentus* strains carrying replicating plasmids were created by transforming the plasmids into the respective strain background by electroporation.

##### pDJO543 (pBX-MCS-4 containing $P_{xyl}$*-3xFLAG-larA-ΔH89*)

The sequence coding for LarA (CCNA_03707) except the C-terminal amino acid H89 was amplified with primers oDJO173 and oDJO203 using chromosomal *C. crescentus* NA1000 DNA as template, purified and cloned into KpnI-cut pDJO145 using Gibson assembly[1].

##### pDJO553 (pBX-MCS-4 containing $P_{xyl}$*-3xFLAG -larA-R28A*)

*larA* was amplified in 2 parts with primers oDJO173 and oDJO207 as well as oDjO206 and oDJO174 respectively, to introduce the R28A mutation using chromosomal *C. crescentus* NA1000 DNA as template, purified and cloned into KpnI-cut pDJO145 using Gibson assembly.

##### pDJO555 (pBX-MCS-4 containing $P_{xyl}$*-3xFLAG -larA-H89A*)

*larA* was amplified with primers oDJO173 and oDJO202 to introduce the H89A mutation using chromosomal *C. crescentus* NA1000 DNA as template, purified and cloned into KpnI-cut pDJO145 using Gibson assembly.

##### pDJO610 (pBX-MCS-4 containing $P_{xyl}$*-3xFLAG-larA-*$HspQ^{YP}$*degron/-PRLRN*)

The sequence coding for LarA (CCNA_03707) was amplified with primers oDJO173 and oDJO221 to replace the 4 C-terminal amino acids with the 4 C-terminal amino acids of *Yersinia pestis* HspQ ($HspQ^{Yp}$, RLRN) using chromosomal *C. crescentus* NA1000 DNA as template, purified and cloned into KpnI-cut pDJO145 using Gibson assembly.

##### pDJO616 (pBX-MCS-4 containing $P_{xyl}$*-3xFLAG-larA-Y2853degron*)

The sequence coding for LarA (CCNA_03707) was amplified with primers oDJO173 and oDJO223 to replace the 6 C-terminal amino acids with the 6 C-terminal amino acids of *Yersinia pestis* Y2853 (SYPIIH) using chromosomal *C. crescentus* NA1000 DNA as template, purified and cloned into KpnI-cut pDJO145 using Gibson assembly.

**pDJO690 (pBX-MCS-4 containing $P_{xyl}$*-3xFLAG-larQ (CCNA_01685)***

*larQ* (CCNA_01685) was amplified with primers oDJO255 and oDJO256 using chromosomal *C. crescentus* NA1000 DNA as template, purified and cloned into KpnI-cut pDJO145 using Gibson assembly.

**pDJO698 (pBX-MCS-4 containing $P_{xyl}$*-3xFLAG-larA -PRISH*)**

The sequence coding for LarA (CCNA_03707) was amplified with primers oDJO173 and oDJO257 to replace the 4 C-terminal amino acids with the 4 C-terminal amino acids of *Caulobacter crescentus* LarQ (RISH) using chromosomal *C. crescentus* NA1000 DNA as template, purified and cloned into KpnI-cut pDJO145 using Gibson assembly.

**pDJO725 (pBX-MCS-4 containing $P_{xyl}$*-3xFLAG-larQ*-Δ5)**

The sequence coding for LarQ (CCNA_01685) except the C-terminal 5 amino acids was amplified with primers oDJO255 and oDJO259 using chromosomal *C. crescentus* NA1000 DNA as template, purified and cloned into KpnI-cut pDJO145 using Gibson assembly.

**pDJO731 (pBX-MCS-4 containing $P_{xyl}$*-3xFLAG-larQ-ΔH109*)**

The sequence coding for LarQ (CCNA_01685) except the C-terminal amino acid H109 was amplified with primers oDJO255 and oDJO260 using chromosomal *C. crescentus* NA1000 DNA as template, purified and cloned into KpnI-cut pDJO145 using Gibson assembly.

**pDJO740 (pBX-MCS-4 containing $P_{xyl}$*-3xFLAG-larQ-H109D*)**

*larQ* (CCNA_01685) was amplified with primers oDJO255 and oDJO269 to introduce the H109D mutation, using chromosomal *C. crescentus* NA1000 DNA as template, purified and cloned into KpnI-cut pDJO145 using Gibson assembly.

**pDJO757 (pBX-MCS-4 containing $P_{xyl}$*-3xFLAG-larQ-PVSVH*)**

The sequence coding for LarQ (CCNA_01685) was amplified with primers oDJO255 and oDJO266 to replace the 4 C-terminal amino acids with the 4 C-terminal amino acids of

*Caulobacter crescentus* LarA (VSVH), using chromosomal *C. crescentus* NA1000 DNA as template, purified and cloned into KpnI-cut pDJO145 using Gibson assembly.

**pDJO760 (pBX-MCS-4 containing $P_{xyl}$*-3xFLAG-larQ-I107A*)**

*larQ* (CCNA_01685) was amplified with primers oDJO255 and oDJO267 to introduce the I107A mutation, using chromosomal *C. crescentus* NA1000 DNA as template, purified and cloned into KpnI-cut pDJO145 using Gibson assembly.

**pDJO763 (pBX-MCS-4 containing $P_{xyl}$*-3xFLAG-larQ-H109A*)**

*larQ* (CCNA_01685) was amplified with primers oDJO255 and oDJO268 to introduce the H109A mutation, using chromosomal *C. crescentus* NA1000 DNA as template, purified and cloned into KpnI-cut pDJO145 using Gibson assembly.

**pDJO785 (pBX-MCS-4 containing $P_{xyl}$*-3xFLAG-larQ-V28A*)**

*larQ* (CCNA_01685) was amplified in two parts with primers oDJO255 and oDJO276 as well as oDJO275 and oDJO256 respectively, to introduce the V28A mutation, using chromosomal *C. crescentus* NA1000 DNA as template, purified and cloned into KpnI-cut pDJO145 using Gibson assembly.

**pDJO788 (pBX-MCS-4 containing $P_{xyl}$*-3xFLAG-larQ-Δ2-10*)**

The sequence coding for LarQ (CCNA_01685) except the N-terminal amino acids 2-10 was amplified with primers oDJO277 and oDJO256 using chromosomal *C. crescentus* NA1000 DNA as template, purified and cloned into KpnI-cut pDJO145 using Gibson assembly.

**pDJO791 (pBX-MCS-4 containing $P_{xyl}$*-3xFLAG-larQ-Δ2-5*)**

The sequence coding for LarQ (CCNA_01685) except the N-terminal amino acids 2-5 was amplified with primers oDJO274 and oDJO256 using chromosomal *C. crescentus* NA1000 DNA as template, purified and cloned into KpnI-cut pDJO145 using Gibson assembly.

**pDJO792 (pBX-MCS-4 containing $P_{xyl}$*-3xFLAG-larQ-S108A*)**

*larQ* (CCNA_01685) was amplified with primers oDJO255 and oDJO273 to introduce the S108A mutation using chromosomal *C. crescentus* NA1000 DNA as template, purified and cloned into KpnI-cut pDJO145 using Gibson assembly.

**pDJO868 (pBX-MCS-4 containing *$P_{xyl}$-3xFLAG-larA-V57Y*)**

*larA* (CCNA_03707) was amplified in two parts, with primers oDJO346 and oDJO174 and oDJO173 and oDJO347 resepectively, to introduce the V57Y mutation using chromosomal *C. crescentus* NA1000 DNA as template, purified and cloned into KpnI-cut pDJO145 using Gibson assembly.

**pDJO871 (pBX-MCS-4 containing *$P_{xyl}$-3xFLAG-larA-V57T*)**

*larA* (CCNA_03707) was amplified in two parts, with primers oDJO348 and oDJO174 and oDJO173 and oDJO349 resepectively, to introduce the V57T mutation using chromosomal *C. crescentus* NA1000 DNA as template, purified and cloned into KpnI-cut pDJO145 using Gibson assembly.

**pDJO873 (pBX-MCS-4 containing *$P_{xyl}$-3xFLAG-larA-Y26A*)**

*larA* (CCNA_03707) was amplified in two parts, with primers oDJO350 and oDJO174 and oDJO173 and oDJO351 resepectively, to introduce the Y26A mutation using chromosomal *C. crescentus* NA1000 DNA as template, purified and cloned into KpnI-cut pDJO145 using Gibson assembly.

**pDJO876 (pBX-MCS-4 containing *$P_{xyl}$-larQ*)**

*larQ* (CCNA_01685) was amplified with primers oDJO253 and oDJO333 using chromosomal *C. crescentus* NA1000 DNA as template, purified and cloned into NdeI-cut pDJO145 using Gibson assembly.

**pDJO880 (pBX-MCS-4 containing *$P_{xyl}$-3xFLAG-larQ-D27A*)**

*larQ* (CCNA_01685) was amplified in two parts with primers oDJO334 and oDJO256 and oDJO255 and oDJO335 respectively, to introduce the D27A mutation, using chromosomal *C. crescentus* NA1000 DNA as template, purified and cloned into KpnI-cut pDJO145 using Gibson assembly.

**pDJO885 (pBX-MCS-4 containing *$P_{xyl}$-3xFLAG-larQ-D29A*)**

*larQ* (CCNA_01685) was amplified in two parts with primers oDJO338 and oDJO256 and oDJO255 and oDJO339 respectively, to introduce the D29A mutation, using chromosomal *C. crescentus* NA1000 DNA as template, purified and cloned into KpnI-cut pDJO145 using Gibson assembly.

**pDJO891 (pBX-MCS-4 containing *$P_{xyl}$-3xFLAG-larQ-F32A*)**

*larQ* (CCNA_01685) was amplified in two parts with primers oDJO342 and oDJO256 and oDJO255 and oDJO343 respectively, to introduce the F32A mutation, using chromosomal *C. crescentus* NA1000 DNA as template, purified and cloned into KpnI-cut pDJO145 using Gibson assembly.

**pDJO894 (pBX-MCS-4 containing *$P_{xyl}$-3xFLAG-larA-V57A*)**

*larA* (CCNA_03707) was amplified in two parts, with primers oDJO344 and oDJO174 and oDJO173 and oDJO345 resepectively, to introduce the V57A mutation using chromosomal *C. crescentus* NA1000 DNA as template, purified and cloned into KpnI-cut pDJO145 using Gibson assembly.

### Supplementary Figures

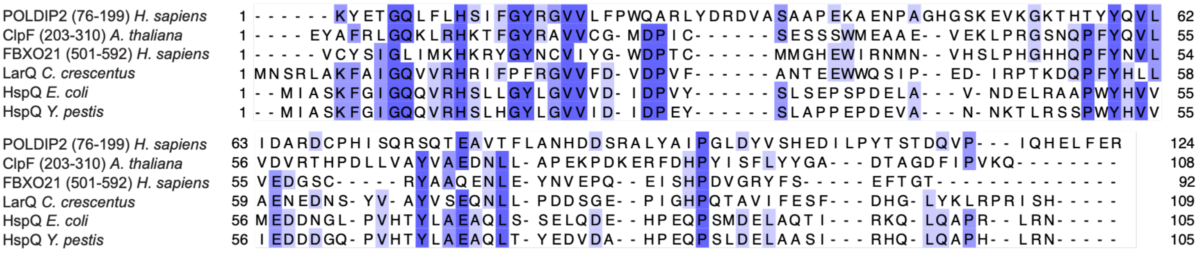

**Figure S1. Multiple sequence alignment for the YccV-like proteins HspQ (*E. coli* and *Y. pestis*) and LarQ (*C. crescentus*) and the YccV domains of *Arabidopsis thaliana* ClpF, human FBXO21 and human POLDIP2.**

For HspQ and LarQ the sequences of the full-length proteins were used, whereas for ClpF, FBXO21 and POLDIP2 the sequences of the YccV domains were used, corresponding to aa203-310 of *A. thaliana* ClpF (Q67Y99), aa501-592 of *Homo sapiens* FBXO21 (O94952) and aa76-199 of Homo sapiens POLDIP2 (Q9Y2S7). Blue tones indicate level of sequence identity.

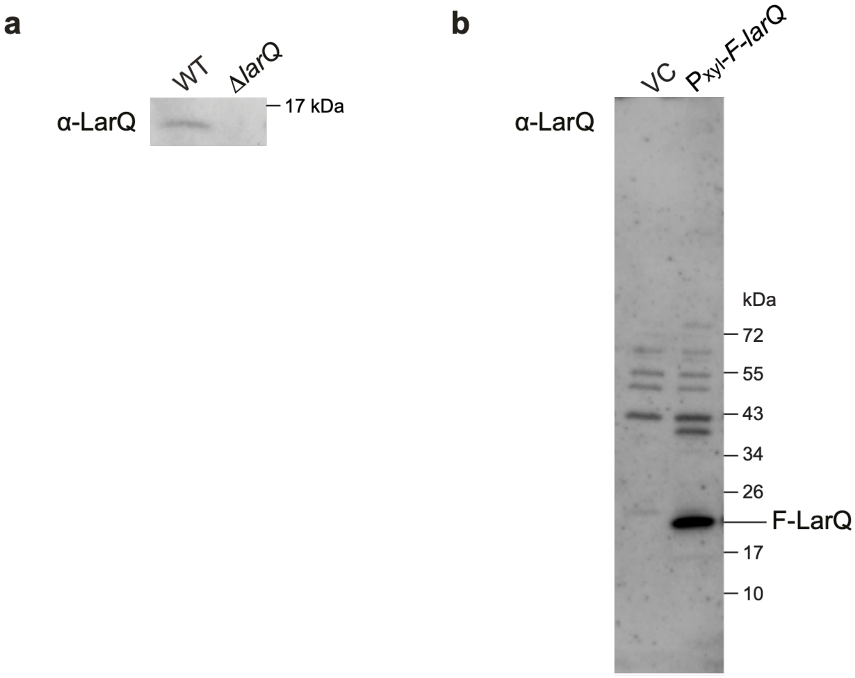

**Figure S2. Validation of the anti-LarQ antiserum.**

**a)** Immunoblot showing LarQ levels in wild type cells (WT) compared to the Δ*larQ* strain (JC125), validating the anti-LarQ antiserum (this study). Representative data are shown.

**b)** Immunoblot showing 3xFLAG-LarQ levels in wild type cells harbourig the plasmid carrying $P_{xyl}$-*3xFLAG-larQ* compared to cells harboring an empty vector (VC), validating the anti-LarQ antiserum (this study). Representative data are shown.

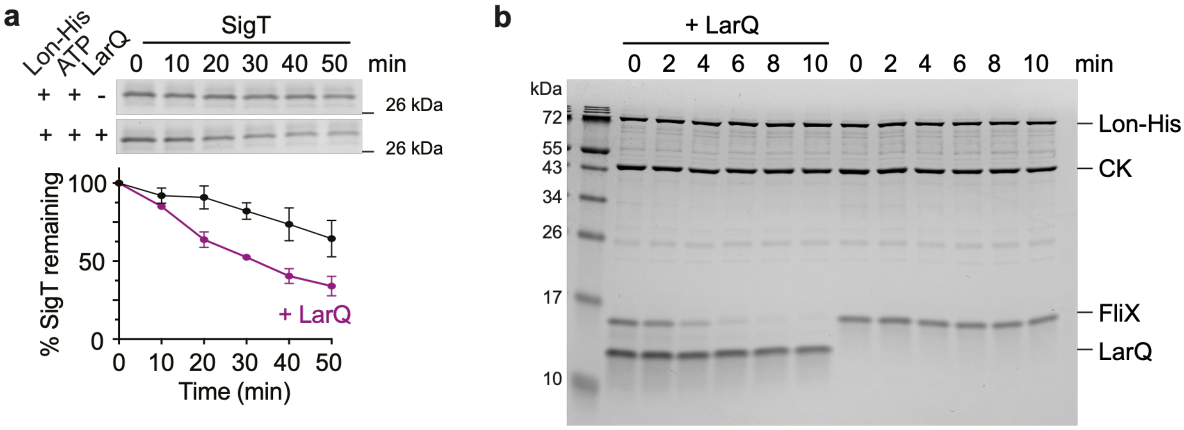

**Figure S3. *In vitro* degradation assays showing LarQ-dependent enhancement of SigT and FliX degradation.**

**a)** *In vitro* degradation of SigT by Lon in the absence (-) or presence of LarQ (+LarQ). The reactions contained 2 µM SigT, 4 µM LarQ when indicated, 0.125 µM Lon-His hexamer and an ATP regeneration system (+ATP; ATP, creatine phosphate, creatine kinase [CK]). Quantifications showing SigT protein levels (normalized to Lon-His levels) as mean values ± SD; $n = 3$ independent experiments.

**b)** Full gel of the *in vitro* degradation assay from Figure 2b showing FliX degradation by Lon in the absence or presence of LarQ (+LarQ). The LarQ protein is visible in the +LarQ reaction and shows only mild degradation within 10 min. The reactions contained 2 µM FliX, 4 µM LarQ when indicated, 0.125 µM Lon-His hexamer and an ATP regeneration system (+ATP; ATP, creatine phosphate, creatine kinase [CK]). Representative gel, $n = 3$ independent experiments.

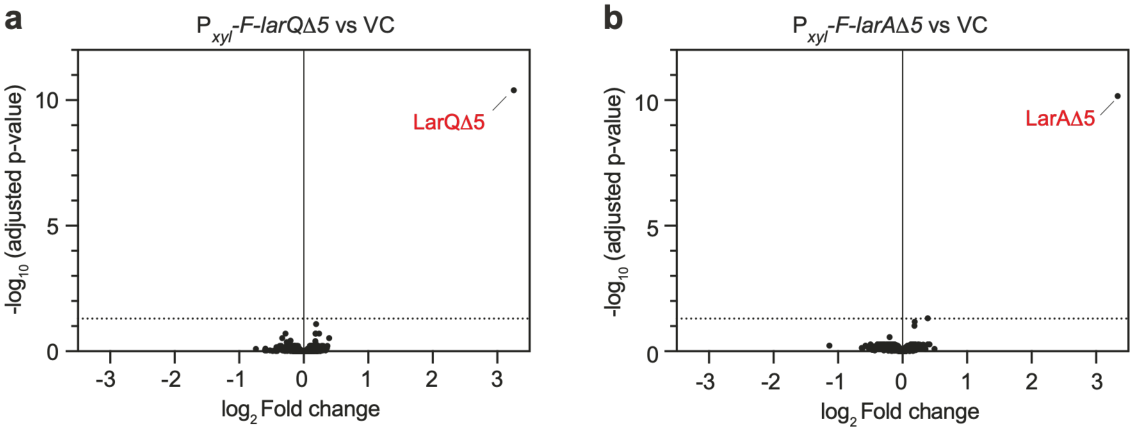

**Figure S4. Overexpression of F-LarQΔ5 and F-LarAΔ5 does not result in significant changes of the proteome.**

**a)** Volcano plot showing proteins affected by F-LarQΔ5 overexpression (*Pxyl-3xFLAG-larQΔ5*) compared to the empty vector control (VC). Analysis of three biological replicates ($n = 3$) is shown (see also Methods and Supplementary Dataset S1).

**b)** same as a) but *Pxyl-3xFLAG-larA*Δ5 vs VC.

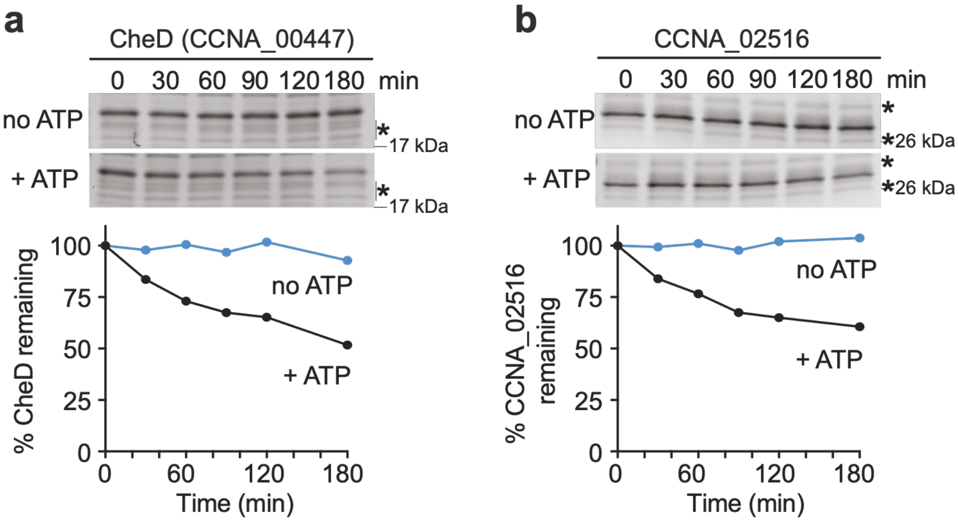

**Figure S5. CheD and CCNA_02516 are degraded by Lon in an ATP-dependent manner.**

**a)** *In vitro* degradation of CheD by Lon-His. The reactions contained 3 µM CheD, 0.125 µM Lon-His hexamer with (+ATP) or without (no ATP) ATP regeneration system (ATP, creatine phosphate, creatine kinase [CK]). Quantifications showing CheD protein levels (no ATP, normalized to Lon-His levels; +ATP, normalized to CK levels).

**b)** same as in a) but CCNA_02516 (3 µM) degradation by Lon-His.

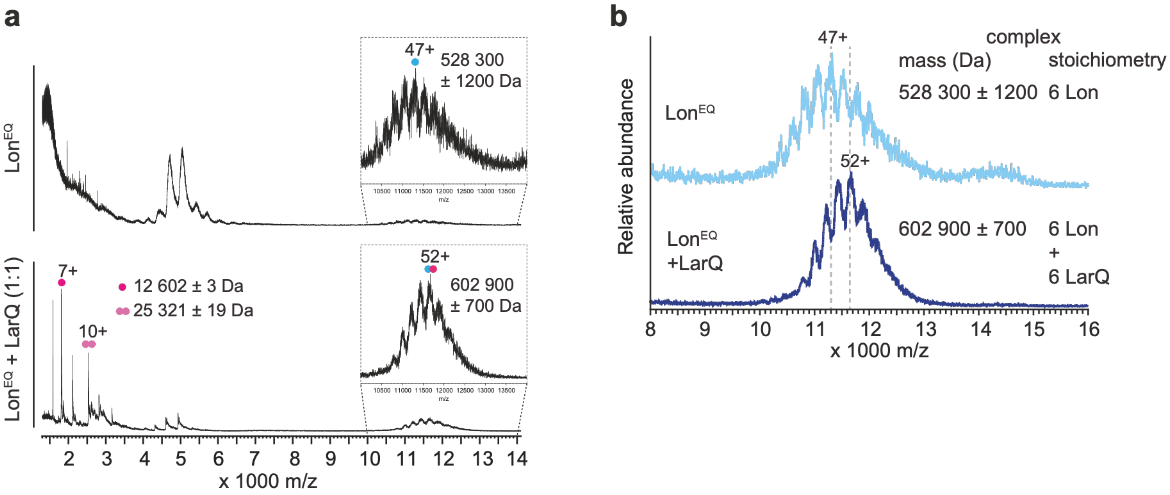

**Figure S6. Native mass spectrometry analysis reveals that 6 LarQ molecules interact with one Lon hexamer.**

**a)** Full native mass spectra of ATP hydrolysis defective Walker-B mutant of Lon, $Lon^{E420Q}$, alone and in the presence of equimolar concentrations of LarQ ($Lon^{EQ}$ + LarQ, 1:1). LarQ was mainly detected as monomers (magenta circle) and to a some extent as dimers (light pink circles). Insets show magnified *m/z* ranges where high molecular weight complexes in the $Lon^{EQ}$ alone and $Lon^{EQ}$ + LarQ samples, respectively, were detected. The main charge states and the experimentally determined molecular weights of LarQ monomers and the detected complexes are indicated. Representative data are shown; $n = 2$ independent experiments.

**b)** Same as a) with selected *m/z* regions shown at higher magnification. Native MS analysis of $Lon^{EQ}$ alone yielded a mass of 528,300 ± 1200 Da, consistent within the expected range of a Lon hexamer (529,464 Da). Incubation of $Lon^{EQ}$ with equimolar concentrations of LarQ increased the experimentally determined mass by 74,600 Da, consistent with the binding of six LarQ molecules (predicted MW of 6 LarQ: 75 930 Da) bound to one $Lon^{EQ}$ hexamer. Representative data are shown; n = 2 independent experiments.

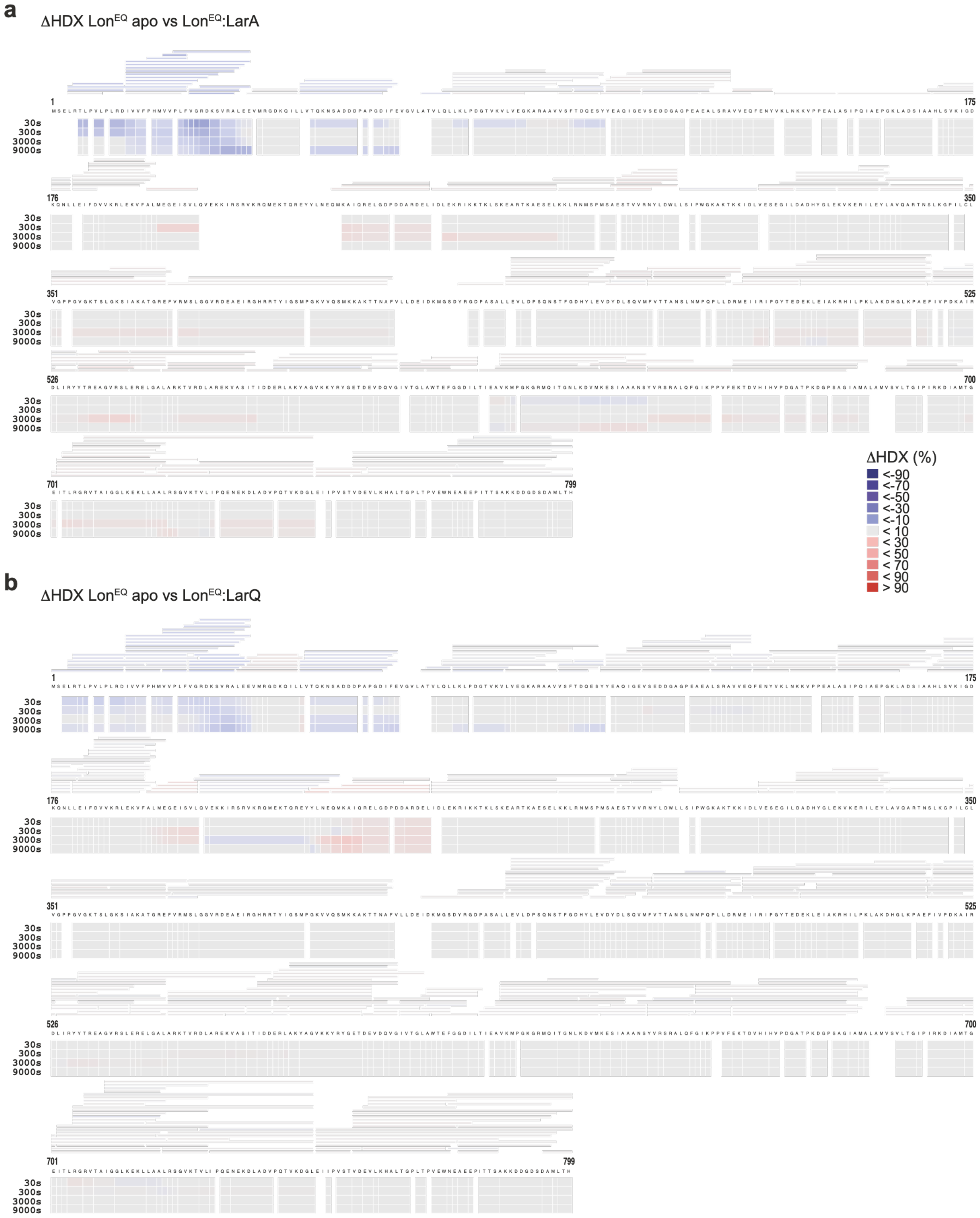

**Figure S7. HDX-MS analysis reveals that specifically the Lon N-terminal region interacts with LarA and LarQ.**

**a)** Differential HDX (ΔHDX) of $Lon^{EQ}$ alone vs $Lon^{EQ}$ + LarA (molar ratio 1:1) plotted as heat map visualizing differences in deuterum uptake of Lon-derived peptides (residues 1-799) between the samples at the different time points. Analyzed peptides are shown as bars above the heatmap, color-coded to the average deuterum uptake over all time points for each peptide.

**b)** same as a) but differential HDX (ΔHDX) of $Lon^{EQ}$ alone vs $Lon^{EQ}$ + LarQ (molar ratio 1:1).

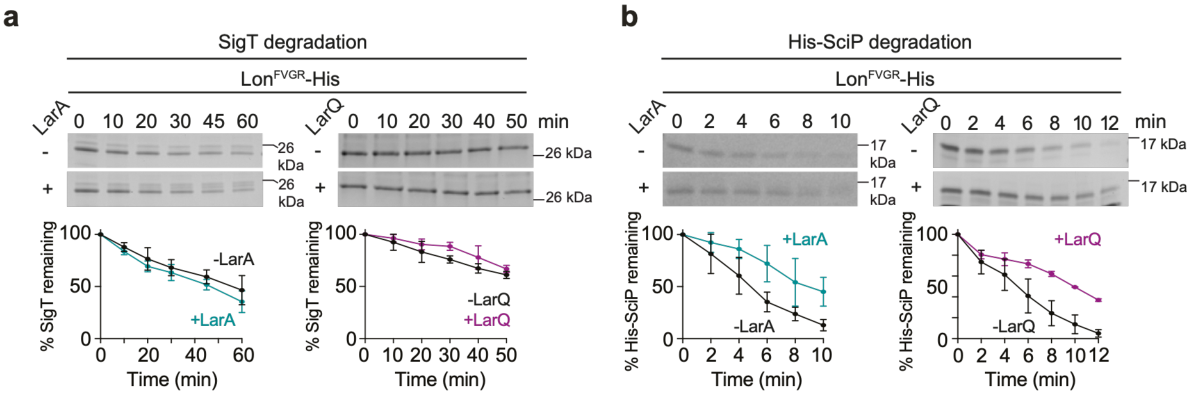

**Figure S8. LarA and LarQ do not influence SigT degradation by $Lon^{FVGR}$ but both inhibit His-SciP degradation by $Lon^{FVGR}$.**

**a)** *In vitro* degradation of SigT by $Lon^{FVGR}$-His, either in the absence of regulator or with LarA (+LarA, left) or with LarQ (+LarQ, right), respectively. The reactions contained 2 µM SigT, 0.2 µM $Lon^{FVGR}$-His hexamer and an ATP regeneration system (ATP, creatine phosphate, creatine kinase [CK]) as well as 2 µM LarA or 3 µM LarQ where indicated. Quantifications showing SigT protein levels (normalized to $Lon^{FVGR}$-His levels) as mean values ± SD; $n = 4$ (- and + LarA) $n = 3$ (- and + LarQ) independent experiments.

**b)** same as a) but *in vitro* degradation of His-SciP (2 µM) instead of SigT. Quantifications showing His-SciP protein levels (normalized to $Lon^{FVGR}$-His levels) as mean values ± SD; $n = 4$ (- and + LarA) $n = 3$ (- and + LarQ) independent experiments.

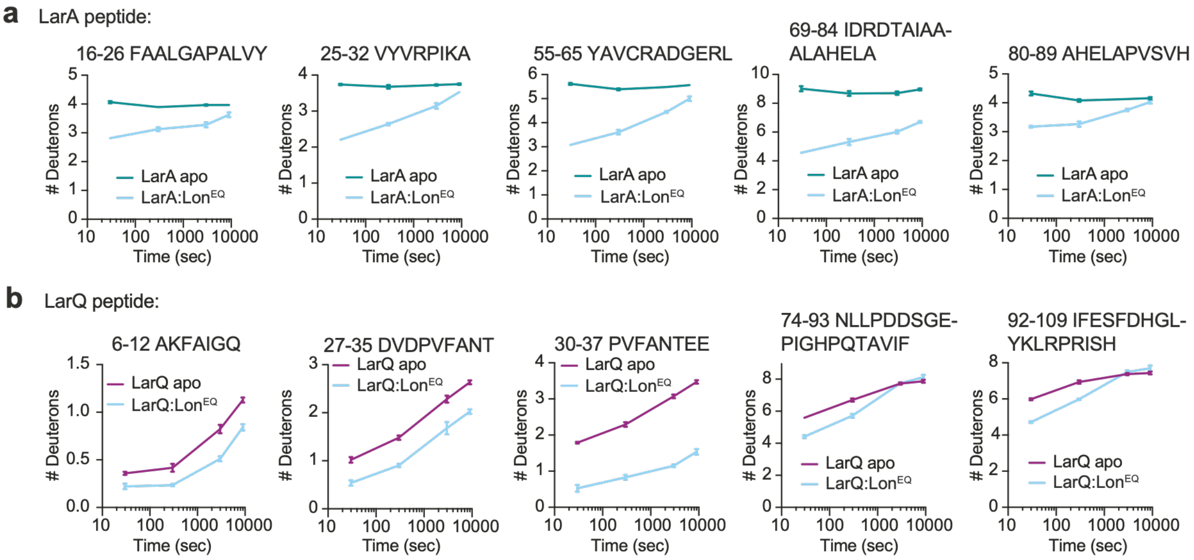

**Figure S9. Specific regions of LarA and LarQ show protection from HDX when co-incubated with Lon$^{EQ}$.**

**a)** and **b)** Deuterium uptake plots for representative peptides from HDX-MS analyses (see Figure 6). Graphs show the mean values ± SD $n = 3$.

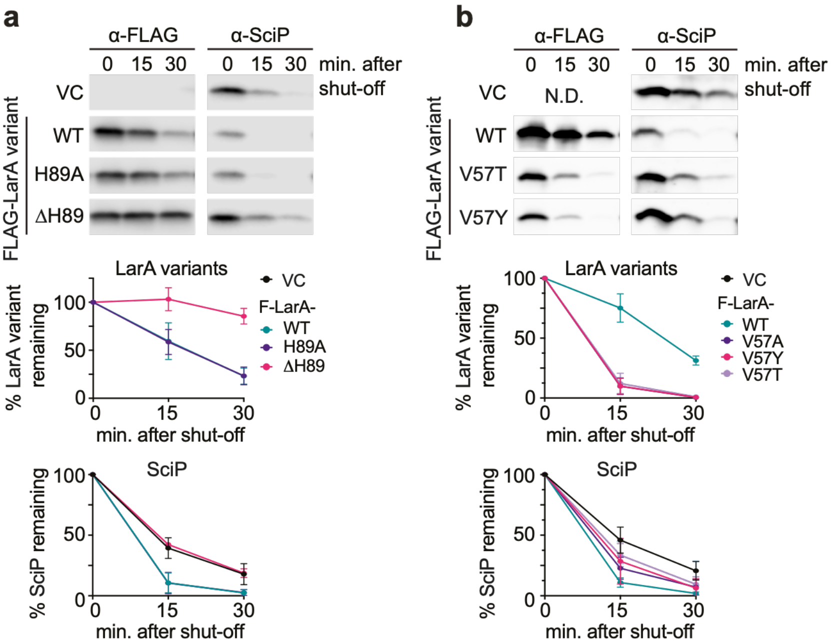

**Figure S10. LarA residues H89 and V57 are important for protein stability and regulation of Lon.**

**a)** Immunoblots showing in vivo stability of 3xFLAG-tagged LarA variants (left side, α-FLAG) and SciP (right side, α-SciP) in wild type cells harbouring an empty vector (VC) or plasmids carrying $P_{xyl}$*-3xFLAG-larA* (WT), $P_{xyl}$*-3xFLAG-larAH89A* (F-LarA-H89A) or $P_{xyl}$*-3xFLAG-larAΔH89* (F-LarA-ΔH89) respectively. The graphs show the mean values ± SD of LarA variant levels ($n = 3$ except $n = 9$ for *F-larA* and $n = 4$ for *F-larAH89A*, biologically independent samples) and of SciP levels ( $n = 3$ except $n = 9$ for *VC* and $n = 10$ for *F-larA*, biologically independent samples).

**b)** Immunoblots showing in vivo stability of 3xFLAG-tagged LarA variants (left side, α-FLAG) and SciP (right side, α-SciP) in wild type cells harbouring an empty vector (VC) or plasmids carrying $P_{xyl}$*-3xFLAG-larA* (WT), $P_{xyl}$*-3xFLAG-larAV57T* (F-LarA-V57T) or $P_{xyl}$*-3xFLAG-larAV57Y* (F-LarA-V57Y) respectively. The graphs show the mean values ± SD of LarA variant levels ($n = 3$ biologically independent samples) and of SciP levels ( $n = 3$ biologically independent samples). Quantification of F-LarA-V57A (reproduced from Figure 6) is shown for comparison.

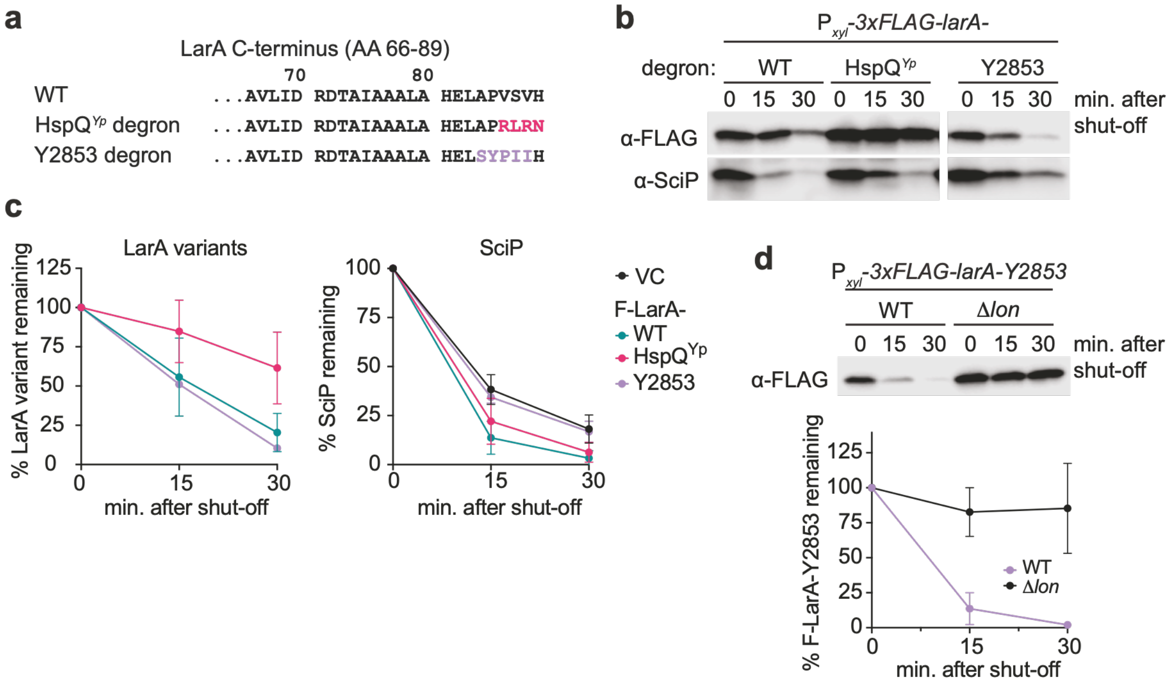

**Figure S11. Substitution of the C-terminal LarA residues with the C-terminal Lon degron of *Y. pestis* Y2853 confers Lon-dependent degradation but does not support LarA function.**

**a)** Schematic illustration of chimeric LarA variants analyzed in b)-d). Amino acids within the C-terminal 6 amino acid residues of LarA, A84, P85, V86, S87, V88 and H89 (PVSVH; WT) were exchanged with the amino acid residues of *Y. pestis* Y2853 at the corresponding positions to generate F-LarA-Y2853 (A84S, P85Y, V86P, S87I, V88I). The LarA-PRLRN$^{YP}$ chimera in which the most C-terminal 4 amino acid residues of LarA were exchanged with the amino residues at the corresponding positions in *Y. pestis* HspQ (V86R, S87L, V88R and H89N) is shown for comparison (see figure 6).

**b)** Immunoblots showing *in vivo* stability of 3xFLAG-tagged LarA variants (α-FLAG) and SciP (α-SciP) in wild type cells harbouring plasmids carrying $P_{xyl}$*-3xFLAG-larA* (WT), $P_{xyl}$*-3xFLAG-larA-HspQ*$^{Yp}$*/PRLRN*$^{Yp}$ (F-LarA-HspQ$^{Yp}$) or $P_{xyl}$*-3xFLAG-larA-Y2853* (F-LarA-Y2853), respectively.

**c)** Graphs showing the mean values ± SD of LarA variant levels (left; $n = 2$ for F-LarA, $n = 3$ for F-LarA-HspQ$^{YP}$ and $n = 1$ for F-LarA-Y2853, biologically independent samples) and of SciP levels (right; $n = 6$ except $n = 4$ for *F-larA-HspQ*$^{YP}$ and $n = 2$ for *F-larA-Y2853*, biologically independent samples) from *in vivo* stability analysis, representative blots are shown in b).

**d)** Immunoblot showing in vivo stability of 3xFLAG-tagged LarA-Y2853 (α-FLAG) in wild type and Δ*lon* cells harbouring a plasmid carrying $P_{xyl}$*-3xFLAG-larA-Y2853*. Graph shows the mean values ± SD of F-LarA-Y2853 levels ($n = 3$ biologically independent samples).

### Supplementary Tables

| ***Caulobacter crescentus* strains** | | | |
| --- | --- | --- | --- |
| **Name** | **Genotype** | **Marker** | **Reference** |
| NA1000 (CB15N) | WT, synchronizable derivative of wild-type CB15 | | Provided by Michael Laub |
| KJ546 (=KG329) | Δ*lon* (NA1000 *lon*::Ω) | $spec^R$ | Lab collection |
| KJ843 | $\Delta rpoH::tet^R$ | $tet^R$ | [2] |
| SG400 | $P_{xylX}$-*dnaKJ* | $spec^R$ | [3] |
| KJ844 | SG400 ($P_{xylX}$-*dnaKJ*) $\Delta rpoH::tet^R$ | $tet^R$ $spec^R$ | [2] |
| JC125 | *NA1000* Δ*CC1613*::Ω (Δ*larQ*) | $spec^R$ | [4] |
| ***Escherichia coli* strains** | | | |
| DH5α | General cloning strain | | Invitrogen |
| BL21-SI/ pCodonPlus | Salt-inducible BL21(DE3) strain for protein expression | $chlor^R$ | Provided by Claes Andréasson |
| BL21 (DE3)/ pLysS | Protein expression strain | $chlor^R$ | Lab collection |
| ER2566 | Lon-deficient B strain for protein expression | | Provided by Peter Chien (originally from NEB) |

**Table S1.** Strains used in this study.

| **Name** | **Description** | **Marker** | **Reference** |
|---|---|---|---|
| pBAD33-Lon6His | pBAD33 derived vector for L arabinose induced Lon-6xHis expression | $chlor^R$ | Provided by Peter Chien |
| pBX-MCS-4 | High copy, xylose-inducible expression | $gent^R$ | [5] |
| pDJO145 | pBX-NdeI-3x-FLAG-KpnI-4 | $gent^R$ | [6] |
| pDJO307 | pBX-MCS-4 containing $P_{xyl}$*-3xFLAG-larA* | $gent^R$ | [7] |
| pDJO374 | pBX-MCS-4 containing $P_{xyl}$*-3xFLAG-larAΔ5* | $gent^R$ | [7] |
| pDJO543 | pBX-MCS-4 containing $P_{xyl}$*-3xFLAG-larAΔH89* | $gent^R$ | This study |
| pDJO553 | pBX-MCS-4 containing $P_{xyl}$*-3xFLAG-larA-R28A* | $gent^R$ | This study |
| pDJO555 | pBX-MCS-4 containing $P_{xyl}$*-3xFLAG-larA-H89A* | $gent^R$ | This study |
| pDJO610 | pBX-MCS-4 containing $P_{xyl}$*-3xFLAG-larA-*$HspQ^{Yp}$*-degron/*$PRLRN^{Yp}$ | $gent^R$ | This study |
| pDJO616 | pBX-MCS-4 containing $P_{xyl}$*-3xFLAG-larA-Y2853-degron* | $gent^R$ | This study |
| pDJO690 | pBX-MCS-4 containing $P_{xyl}$*-3xFLAG-larQ* | $gent^R$ | This study |
| pDJO698 | pBX-MCS-4 containing $P_{xyl}$*-3xFLAG-larA-PRISH* | $gent^R$ | This study |
| pDJO703 | pSUMO-YHRC containing *6xHis-SUMO-larQ* | $kan^R$ | This study |
| pDJO725 | pBX-MCS-4 containing $P_{xyl}$*-3xFLAG-larQΔ5* | $gent^R$ | This study |
| pDJO731 | pBX-MCS-4 containing $P_{xyl}$*-3xFLAG-larQΔH109* | $gent^R$ | This study |
| pDJO740 | pBX-MCS-4 containing $P_{xyl}$*-3xFLAG-larQ-H109D* | $gent^R$ | This study |
| pDJO757 | pBX-MCS-4 containing $P_{xyl}$*-3xFLAG-larQ-PVSVH* | $gent^R$ | This study |
| pDJO760 | pBX-MCS-4 containing $P_{xyl}$*-3xFLAG-larQ-I107A* | $gent^R$ | This study |
| pDJO763 | pBX-MCS-4 containing $P_{xyl}$*-3xFLAG-larQ-H109A* | $gent^R$ | This study |
| pDJO785 | pBX-MCS-4 containing $P_{xyl}$*-3xFLAG-larQ-V28A* | $gent^R$ | This study |
| pDJO788 | pBX-MCS-4 containing $P_{xyl}$*-3xFLAG-larQ-Δ2-10* | $gent^R$ | This study |
| pDJO791 | pBX-MCS-4 containing $P_{xyl}$*-3xFLAG-larQ-Δ2-5* | $gent^R$ | This study |
| pDJO792 | pBX-MCS-4 containing $P_{xyl}$*-3xFLAG-larQ-S108A* | $gent^R$ | This study |
| pDJO868 | pBX-MCS-4 containing $P_{xyl}$*-3xFLAG-larA–V57Y* | $gent^R$ | This study |
| pDJO871 | pBX-MCS-4 containing $P_{xyl}$*-3xFLAG-larA–V57T* | $gent^R$ | This study |

| | | | |
|---|---|---|---|
| pDJO873 | pBX-MCS-4 containing $P_{xyl}$*-3xFLAG-larA–Y26A* | $gent^R$ | This study |
| pDJO876 | pBX-MCS-4 containing $P_{xyl}$*-larQ* | $gent^R$ | This study |
| pDJO880 | pBX-MCS-4 containing $P_{xyl}$*-3xFLAG-larQ-D27A* | $gent^R$ | This study |
| pDJO885 | pBX-MCS-4 containing $P_{xyl}$*-3xFLAG-larQ-D29A* | $gent^R$ | This study |
| pDJO891 | pBX-MCS-4 containing $P_{xyl}$*-3xFLAG-larQ-F32A* | $gent^R$ | This study |
| pDJO894 | pBX-MCS-4 containing $P_{xyl}$*-3xFLAG-larA–V57A* | $gent^R$ | This study |
| pHis-Scip | pET-6xHis-sciP | $amp^R$ | [8] |
| pMF58-c4 | pSUMO-YHRC containing *6xHis-SUMO-fliX* | $kan^R$ | [7] |
| pMF59 | pSUMO-YHRC containing *6xHis-SUMO-sigT* | $kan^R$ | [9] |
| pMF65-c5 | pSUMO-YHRC containing *6xHis-SUMO-larA* | $kan^R$ | [7] |
| pMF79-c5 | pSUMO-YHRC containing *6xHis-SUMO-lon-E420Q* (E420Q*:* mutation in the Walker B motive) | $kan^R$ | [7] |
| pML38 | pBAD33 containing $lon^{FVGR}$*-6xHis* | $chlor^R$ | This study |
| pML191 | pBAD33 containing $lon^{K}$*-6xHis* | $chlor^R$ | This study |
| pRET21 | pSUMO-YHRC containing *6xHis-SUMO-cheD* (CCNA_00447) | $kan^R$ | This study |
| pRET18 | pSUMO-YHRC containing *6xHis-SUMO-CCNA_02516* | $kan^R$ | This study |
| pSUMO-YHRC | Plasmid for protein expression using $P_{T7}$ with an N-terminal 6xHis-SUMO tag; RRID: Addgene_54336 | $kan^R$ | [10] |

**Table S2.** Plasmids used in this study.

| **Name** | **Sequence (5’-3’)** | **Reference** |
| --- | --- | --- |
| oDJO173 | GACTACAAGGACGACGACGACAAGGGTACCATGACGCCCAGCACCCAACAC | [7] |
| oDJO174 | AGTGGATCCCCCGGGCTGCAGTTAGGTACCCTAGTGGACAGACACCG | [7] |
| oDJO202 | AGTGGATCCCCCGGGCTGCAGTTAGGTACCCTACGCGACAGACACCG | This study |
| oDJO203 | AGTGGATCCCCCGGGCTGCAGTTAGGTACCCTAGACAGACACCG | This study |
| oDJO206 | GCTCGTCTATGTCGCACCGATCAAGGCCG | This study |
| oDJO207 | CGGCCTTGATCGGTGCGACATAGACGAGC | This study |
| oDJO221 | AGTGGATCCCCCGGGCTGCAGTTAGGTACCCTAGTTGCGCAGATGCGGCGCCAG | This study |
| oDJO223 | AGTGGATCCCCCGGGCTGCAGTTAGGTACCCTAGTGGATGATCGGATACGACAGCTCATG | This study |
| oDJO251 | TAACGATATTATTGAGGCTCACAGAGAACAGATTGGTGGGATGAATTCTCGTCTCG | This study |
| oDJO252 | GTGCGGCCGCAAGCTTGTCGACGGAGCTCGAATTCGGATCTCAGTGCGAGATTCG | This study |
| oDJO253 | GCTCGAGTTTTGGGGAGACGACCATATGAATTCTCGTCTCG | This study |
| oDJO255 | GACTACAAGGACGACGACGACAAGGGTACCATGAATTCTCGTCTCG | This study |
| oDJO256 | AGTGGATCCCCCGGGCTGCAGTTAGGTACCTCAGTGCGAGATTCG | This study |
| oDJO257 | AGTGGATCCCCCGGGCTGCAGTTAGGTACCCTAGTGCGAGATTCGCGGCGCCAG | This study |
| oDJO259 | AGTGGATCCCCCGGGCTGCAGTTAGGTACCTCAGCGCAGCTTGTAG | This study |
| oDJO260 | AGTGGATCCCCCGGGCTGCAGTTAGGTACCTCACGAGATTCGC | This study |
| oDJO266 | AGTGGATCCCCCGGGCTGCAGTTAGGTACCTCAGTGGACAGACACCGGGCGCAGCTTGTAG | This study |
| oDJO267 | AGTGGATCCCCCGGGCTGCAGTTAGGTACCTCAGTGCGACGCTCGCGGGC | This study |
| oDJO268 | AGTGGATCCCCCGGGCTGCAGTTAGGTACCTCACGCCGAGATTCGCGGGC | This study |
| oDJO269 | AGTGGATCCCCCGGGCTGCAGTTAGGTACCTCAGTCCGAGATTCGCGGGC | This study |
| oDJO270 | AGTGGATCCCCCGGGCTGCAGTTAGGTACCTCACTCATCGATTCGCGGGC | This study |
| oDJO273 | AGTGGATCCCCCGGGCTGCAGTTAGGTACCTCAGTGCGCGATTCGCGGGC | This study |
| oDJO274 | GACTACAAGGACGACGACGACAAGGGTACCATGGCCAAATTCGCGATCG | This study |
| oDJO275 | GGTGGTGTTCGACGCCGATCCGGTTTTCGC | This study |
| oDJO276 | GCGAAAACCGGATCGGCGTCGAACACCACC | This study |
| oDJO277 | GACTACAAGGACGACGACGACAAGGGTACCATGGGACAGGTCGTCAGGCAC | This study |

| | | |
|---|---|---|
| oDJO333 | CACCGTCATGGTCTTTGTAGTCCATATGTTAGTGCGAGATTCGCGG | This study |
| oDJO334 | CAGAGGGGTGGTGTTCGCCGTCGATCCGGTTTTC | This study |
| oDJO335 | GAAAACCGGATCGACGGCGAACACCACCCCTCTG | This study |
| oDJO338 | GTGGTGTTCGACGTCGCTCCGGTTTTCGCCAAC | This study |
| oDJO339 | GTTGGCGAAAACCGGAGCGACGTCGAACACCAC | This study |
| oDJO342 | GACGTCGATCCGGTTGCCGCCAACACCGAG | This study |
| oDJO343 | CTCGGTGTTGGCGGCAACCGGATCGACGTC | This study |
| oDJO344 | CAGACGCTGTATGCGGCCTGCCGCGCCGATG | This study |
| oDJO345 | CATCGGCGCGGCAGGCCGCATACAGCGTCTG | This study |
| oDJO346 | CAGACGCTGTATGCGTACTGCCGCGCCGATG | This study |
| oDJO347 | CATCGGCGCGGCAGTACGCATACAGCGTCTG | This study |
| oDJO348 | CAGACGCTGTATGCGACCTGCCGCGCCGATGG | This study |
| oDJO349 | CCATCGGCGCGGCAGGTCGCATACAGCGTCTG | This study |
| oDJO350 | CGCCCGCGCTCGTCGCTGTCCGACCGATCAAGG | This study |
| oDJO351 | CCTTGATCGGTCGGACAGCGACGAGCGCGGGCG | This study |
| oML30 | CCTCAGCCTCGTTCCACTCCACCGGCGTGAGGGGGC | This study |
| oML35 | GCGCGCACGGATTTATCGGCGGCCGCAGCTAGCGG | This study |
| oML36 | CGCACATGGTGGTGCCGCTAGCTGCGGCCGCCGATAAATC | This study |
| oML40 | CACCAAGGCCGAGAGCGAGC | This study |
| oML41 | GTCGCGGATCGCCTTGTCGG | This study |
| oML142 | TGCCCGATGGCACCGTGGCCGTTCTGGTCGAAGG | This study |
| oML143 | TTGCCTTCGACCAGAACGGCCACGGTGCCATCGGGCA | This study |
| oMJF09 | ATGCCATAGCATTTTTATCC | [7] |
| oMJF10 | CCTGATACAGATTAAATC | [7] |
| oRET10 | TAACGATATTATTGAGGCTCACAGAGAACAGATTGGTGGGATGAGCCGTCCGATCGAAC | This study |
| oRET11 | CGGCCGCAAGCTTGTCGACGGAGCTCGAATTCGGATCTTAACGGGCGCG | This study |
| oRET12 | TAACGATATTATTGAGGCTCACAGAGAACAGATTGGTGGGATGACCTCATTCCATCACGA | This study |
| oRET13 | GTGCGGCCGCAAGCTTGTCGACGGAGCTCGAATTCGGATCCTAGAACAGA | This study |
| Pxyl-for | CCCACATGTTAGCGCTACCAAGTGC | [5] |
| M13-for | GCCAGGGTTTTCCCAGTCACGA | [5] |
| T7 | TAATACGACTCACTATAGGG | Common primer |
| T7 terminator | GCTAGTTATTGCTCAGCGG | Common primer |

**Table S3.** Plasmids used in this study.

| **Data Set (LarA perspective with Lon)** | **LarA apo (control)** | **LarA+Lon** |
| --- | --- | --- |
| **HDX reaction details** | 1:10 dilution | 1:10 dilution |
| **HDX time course (sec)** | 30, 300, 3000, 9000 | 30, 300, 3000, 9000 |
| **HDX control samples** | none | none |
| **Back-exchange (mean / IQR over entire project)** | unknown | |
| **# of peptides** | 40 | 39 |
| **Sequence coverage** | 100.00% | 100.00% |
| **Average peptide length / Redundancy** | 13.28 / 5.97 | 13.26 / 5.81 |
| **Replicates** | 3 | 3 (2 at 30s) |
| **Repeatability (avg. stddev of #D)** | 0.051 | 0.0439 |
| **Significant differences in HDX (delta HDX > X D - 95% CI)** | n/a | 0.3653 D |
| **Data Set (Lon perspective with +LarA)** | Lon Apo (control) | Lon+LarA |
| **HDX reaction details** | 1:10 dilution | 1:10 dilution |
| **HDX time course (sec)** | 30, 300, 3000, 9000 | 30, 300, 3000, 9000 |
| **HDX control samples** | none | none |
| **Back-exchange (mean / IQR over entire project)** | unknown | |
| **# of peptides** | 226 | 226 |
| **Sequence coverage** | 94.12% | 94.12% |
| **Average peptide length / Redundancy** | 17.15 / 4.85 | 17.15 / 4.85 |
| **Replicates** | 3 | 3 (2 at 30s) |
| **Repeatability (avg. stddev of #D)** | 0.0742 | 0.0495 |
| **Significant differences in HDX (delta HDX > X D - 95% CI)** | n/a | 0.4884 D |
| **Data Set (LarQ perspective with Lon)** | LarQ Apo (control) | LarQ+Lon |
| **HDX reaction details** | 1:10 dilution | 1:10 dilution |
| **HDX time course (sec)** | 30, 300, 3000, 9000 | 30, 300, 3000, 9000 |
| **HDX control samples** | none | none |
| **Back-exchange (mean / IQR over entire project)** | unknown | |

| | | |
|---|---|---|
| **# of peptides** | 37 | 37 |
| **Sequence coverage** | 97.25% | 97.25% |
| **Average peptide length / Redundancy** | 16.16 / 5.49 | 16.16 / 5.49 |
| **Replicates** | 3 | 3 |
| **Repeatability (avg. stddev of #D)** | 0.0398 | 0.0678 |
| **Significant differences in HDX (delta HDX > X D - 95% CI)** | n/a | 0.2078 D |
| **Data Set (Lon perspective with +LarQ)** | Lon Apo (control) | Lon+LarQ |
| **HDX reaction details** | 1:10 dilution | 1:10 dilution |
| **HDX time course (sec)** | 30, 300, 3000, 9000 | 30, 300, 3000, 9000 |
| **HDX control samples** | none | none |
| **Back-exchange (mean / IQR over entire project)** | unknown | |
| **# of peptides** | 390 | 390 |
| **Sequence coverage** | 98.50% | 98.50% |
| **Average peptide length / Redundancy** | 17.74 / 8.66 | 17.74 / 8.66 |
| **Replicates** | 3 | 3 |
| **Repeatability (avg. stddev of #D)** | 0.0602 | 0.073 |
| **Significant differences in HDX (delta HDX > X D - 95% CI)** | n/a | 0.2916 D |

**Table S4.** Experimental details of the HDX-MS experiments.

### Legend of Supplementary Dataset

**Dataset S1.** Quantitative proteomics of LarQ and LarA overexpressing cells.
